# Interface mimicry enables proteome-scale interaction discovery and modeling beyond coevolution

**DOI:** 10.64898/2026.12.09.771118

**Authors:** Shuhao Xiao, Pius Galli, Anna M. Diaz-Rovira, Yanxiang Meng, Shohei Asami, Ye Wei, Andreas Scheck, Sae Ito, Michael M. Bronstein, Nicolas H. Thomä, Bruno E. Correia

**Author notes:** These authors contributed equally (Shuhao Xiao, Pius Galli).

## Abstract

Protein-protein interactions (PPIs) are governed by geometric and physicochemical complementarity at binding interfaces. Although PPI modeling has advanced significantly in recent years, it remains challenging when protein partners lack coevolutionary signals in their sequences. We reason that this limitation can be addressed by a complementary approach that leverages recurring local geometric and physicochemical patterns at the surface level. Here, we apply MaSIF-mimicry, a previously introduced framework for identifying interface mimicry, to discover PPIs at proteome-scale. Evidence from our analysis of two predicted human interactomes supports this strategy: structurally diverse proteins extensively reused related interfaces across a range of interface-backbone similarity levels. We applied this framework to uncover cross-species host-pathogen interactions and chemically induced interactions with the ubiquitin ligase cereblon. Across these cases, MaSIF-mimicry-derived binding poses provided structural priors that improved co-folding predictions and enabled prioritization of experimentally validated binders. Together, these findings establish interface similarity as a transferable source of structural information for discovering and modeling interactions beyond sequence homology and coevolution.

## INTRODUCTION

Protein-protein interactions (PPIs) arise from geometric and physicochemical complementarity at binding interfaces and are central to cellular organization and regulation^1,2^. Recent co-folding models can accurately predict protein complexes when informative templates or paired evolutionary signals are available^3–5^. However, prediction remains difficult when partners lack detectable coevolutionary signals in paired multiple sequence alignments (MSAs), as often occurs in cross-species^6^ and chemically induced interactions^7^. Systematic experimental assessments further suggest that current AI-based approaches recover only a subset of experimentally detectable PPIs, highlighting the need for complementary strategies for interaction discovery^8^.

Approaches that interrogate molecular interaction patterns directly at protein surfaces could therefore complement co-folding by identifying candidate partners based on compatible surface features and providing reasonable starting geometries without relying on evolutionary coupling^9^. We previously introduced molecular surface interaction fingerprints (MaSIF), a geometric deep learning framework that encodes the local geometric and physicochemical properties of protein surfaces^10–12^. Building on this representation, we further developed MaSIF-mimicry, a surface-based framework that searches for proteins presenting local interfaces similar to those of a known binding partner^13^.

Given a known PPI, MaSIF-mimicry uses one partner’s binding surface as a query to identify potential alternative binders to the same target. The resulting surface alignment is then transferred to the candidate protein to generate a predicted binding pose. This strategy is motivated by structural observations that a common target surface can engage multiple, sometimes evolutionarily unrelated partners through similar local geometric or physicochemical features^14–20^. These observations suggest that shared recognition features can enable proteins with different overall structures to bind the same target, providing a biological basis for discovering interactions in nature through interface mimicry. However, the prevalence of such interface similarity across the human proteome and its utility for discovering additional binding partners remain unclear. To this end, we first compared interfaces across the human interactome and two biologically distinct interaction systems to examine the prevalence of interface mimicry within natural PPIs. Analysis of two predicted human PPI datasets revealed extensive reuse of related local interfaces among proteins with limited global-fold similarity.

We therefore applied this approach to two biologically important settings that provide particularly stringent tests of this concept. In host-pathogen interactions where paired evolutionary information across host and pathogen lineages is often sparse, pathogen effectors can exploit or mimic host interaction surfaces despite limited sequence or global structural similarity. For example, *Legionella pneumophila* secretes hundreds of effectors that reprogram host signaling, trafficking, and protein-degradation pathways^21,22^. In addition, molecular glue degraders (MGDs) present a distinct case: they recruit non-native substrates to E3 ubiquitin ligases^23,24^, creating interfaces without shared evolutionary history. For the E3 ligase CRBN, recruited proteins lack a universal sequence or global structural consensus, making it difficult to prospectively identify and structurally model its target space^13,25–30^.

Using mimicry-derived poses as co-folding templates, we identified three experimentally supported interactions between *L. pneumophila* effectors and human proteins. We further expanded the latent CRBN interactome by identifying 110 additional pomalidomide-dependent binding proteins and found that mimics of different degron interfaces vary markedly in prevalence across the human proteome. Finally, controlled comparisons showed that MaSIF-mimicry-derived complex templates improved co-folding predictions relative to MSA-based prediction or individual-chain templates. Together, these results establish interface mimicry as a way to retrieve proteome-scale structural priors and discover and model interactions that lack detectable evolutionary coupling.

## RESULTS

### Benchmarking MaSIF for identifying similar surfaces

By focusing on local geometric and physicochemical surface patterns, MaSIF can identify related functional sites even between evolutionarily distant proteins, potentially revealing shared binding partners or convergent interaction modes^9^. To exploit this property systematically, we developed MaSIF-mimicry to identify similar protein surface patches^13^. Amongst other applications, MaSIF was originally trained to recognize complementary interaction surfaces^10^. In the MaSIF-seed framework, we align a chosen target-protein interface, with inverted surface features, against a pool of surface patches to identify potential binding partners^11^. MaSIF-mimicry modifies this procedure by aligning query and target patches without feature inversion, favoring surfaces with similar rather than complementary geometric and physicochemical patterns. Following alignment, correspondence between the superimposed patches is evaluated using a post hoc metric, the MaSIF similarity score, which summarizes the Euclidean distances between matched fingerprint pairs to a range of 0 to 1 and provides a quantitative measure for ranking candidate surface similarities^13^ (**Fig. 1A**; see **Methods**).

**Figure 1.**
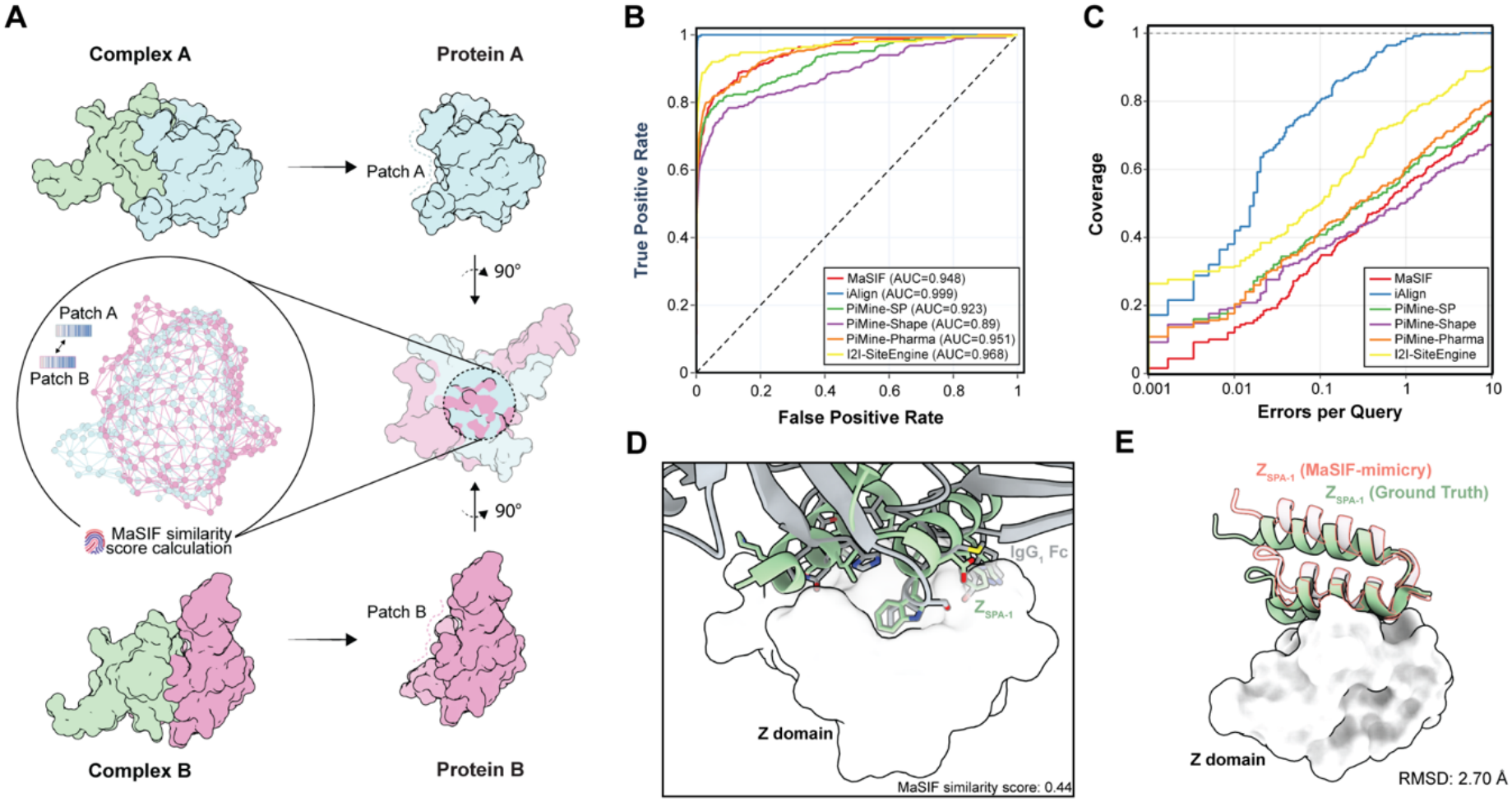
Benchmarking MaSIF-mimicry and its application in binder discovery. **(A)** Overview of surface-based interface comparison using MaSIF-mimicry. For the Dimer597 benchmark, surface patches extracted from known protein-protein interfaces are compared. For the downstream human-PPI analysis, comparisons are restricted to binding partners that engage overlapping regions of a shared target protein. **(B)** ROC curves for comparative benchmarks for interface similarity on the Dimer597 dataset. **(C)** Coverage versus Errors per Query (EPQ) curves using different criteria for predicting positive pairs. **(D)** MaSIF similarity score computed between the interfaces of IgG1 Fc (gray) and Z_SPA-1_ (green). **(E)** Predicted binding mode of Z_SPA-1_ (transparent, highlighted with a red outline), obtained by MaSIF-mimicry by aligning to the IgG1 Fc interface (not shown), has an RMSD of 2.70 Å to the ground truth (green, PDB: 1LP1).

To show that MaSIF-mimicry can identify similar surfaces, we first benchmarked it against established interface comparison tools, including iAlign, PiMine, and I2I-SiteEngine^31^. We used the Dimer597 dataset, which comprises 597 interfaces and all pairwise comparisons reported for the benchmark, including 373 related interface pairs and 176,875 unrelated pairs defined by shared SCOP superfamily membership and conservation of interfacial contacts^32^. From the 373 related interface pairs, we removed those involving PDBs included in the MaSIF training dataset to avoid leakage, leaving 250 related pairs. We evaluated each interface pair independently, and the resulting MaSIF similarity scores served as the classification decision variable. We summarized performance using a receiver operating characteristic (ROC) curve, generated by varying the similarity-score threshold and calculating the corresponding true-positive and false-positive rates (**Fig. 1B**). MaSIF achieved a ROC-AUC of 0.948, demonstrating strong discrimination despite its distinct surface representation, though dedicated interface-comparison methods achieved higher coverage at stringent error limits (**Fig. 1C**).

Importantly, given a known binder, MaSIF-mimicry can identify proteins with distinct overall folds that present similar binding surfaces and nominate them as alternative binders. This process does not rely on a resolved complex between each candidate and the target. The surface alignment proposed by MaSIF-mimicry provides a starting pose for modeling the candidate-target interaction.

To demonstrate this concept, we used MaSIF-mimicry to align the binding surfaces of the affibody Z_SPA_-1 (PDB: 1LP1, chain A) and IgG1 Fc (PDB: 1FC2, chain D). These two structurally distinct ligands recognize the same region of the Z domain. Despite their markedly different backbone architectures, their interfaces displayed substantial local surface similarity, with a MaSIF similarity score of 0.44 (**Fig. 1D**). We transferred the transformation obtained by aligning the Z_SPA-1_ surface patch to the IgG1 Fc interface to the full Z_SPA-1_ protein, generating a predicted Z-domain-bound pose. The resulting pose closely resembles the experimentally observed interaction, with a Cα RMSD of 2.70 Å (**Fig. 1E**). Thus, surface similarity alone was sufficient both to recognize two structurally unrelated ligands as interface mimics and to recover an approximately native binding orientation. For subsequent analyses, we retained a permissive MaSIF similarity threshold of 0.40 to accommodate partial surface mimicry across distinct protein scaffolds, along with the geometric alignment criteria described in the **Methods**.

These results show that MaSIF-mimicry detects convergent surface patterns presented by structures with substantial divergence in global structure and evolutionary origin, providing a route from surface similarity to binder discovery.

### Extensive reuse of interface features in human PPIs

Recent advances in structural prediction tools have enabled high-accuracy, large-scale modeling of protein complexes^3,33^. To assess the prevalence of interface mimicry in the human interactome, we used MaSIF-mimicry to survey local surface similarity among binding partners predicted to engage the same target site. We used quaternary structures from ProtVar^34^ and the AlphaFold Protein Structure Database (AFDB)^35^, two data sources containing more than 20,000 high-quality human protein complexes generated by AF-Multimer, to systematically investigate interface mimicry within the human proteome. We specifically examined cases in which two ligands interact with an overlapping binding site (defined as ≥ 70% of interface residues in common) on the same target protein across the predicted human interactome.

In total, 38,160 human PPI pairs in AFDB and 51,288 in ProtVar meet this criterion. We used MaSIF-mimicry to evaluate interface similarity by aligning the surface patches of two different binding partners that interact with the same target interface. This analysis strategy is similar to the one shown in **Fig. 1A**. In parallel, we used iAlign^32^ to measure interface similarity. Interestingly, the interface similarity measured by two orthogonal methods showed a strong correlation, with Pearson correlation coefficients of 0.85 and 0.78 in AFDB and ProtVar, respectively (**Fig. S1A** and **S1F**).

Overall, more than 90% of PPI pairs exhibited significant interface similarity (i.e., MaSIF similarity score ≥ 0.4), regardless of fold similarity. Importantly, when a pair shared significant interface similarity, MaSIF-mimicry alignment predicted correct binding modes in most cases (i.e., interface root-mean-square deviation (iRMSD) of shared target proteins less than 5 Å; **Fig. S1B**). Within the group that shares high local interface similarity, interface sequence identity (measured by iAlign) varies across pairs, ranging from 0.08 to 1.0, with a median of 0.69 (**Fig. S1C**). While most of these cases arose from significant global fold homology between the two proteins, this still holds for a significant fraction of pairs with low TM-scores (**Fig. S1D** and **S1G**). Notably, in most cases, high MaSIF similarity was accompanied by substantial interface-backbone similarity (iTM-score ≥ 0.5; **Fig. 2A**, **S1E**, and **S1H**), indicating that recurring surface similarity most commonly occurs with related local structural frameworks.

**Figure 2.**
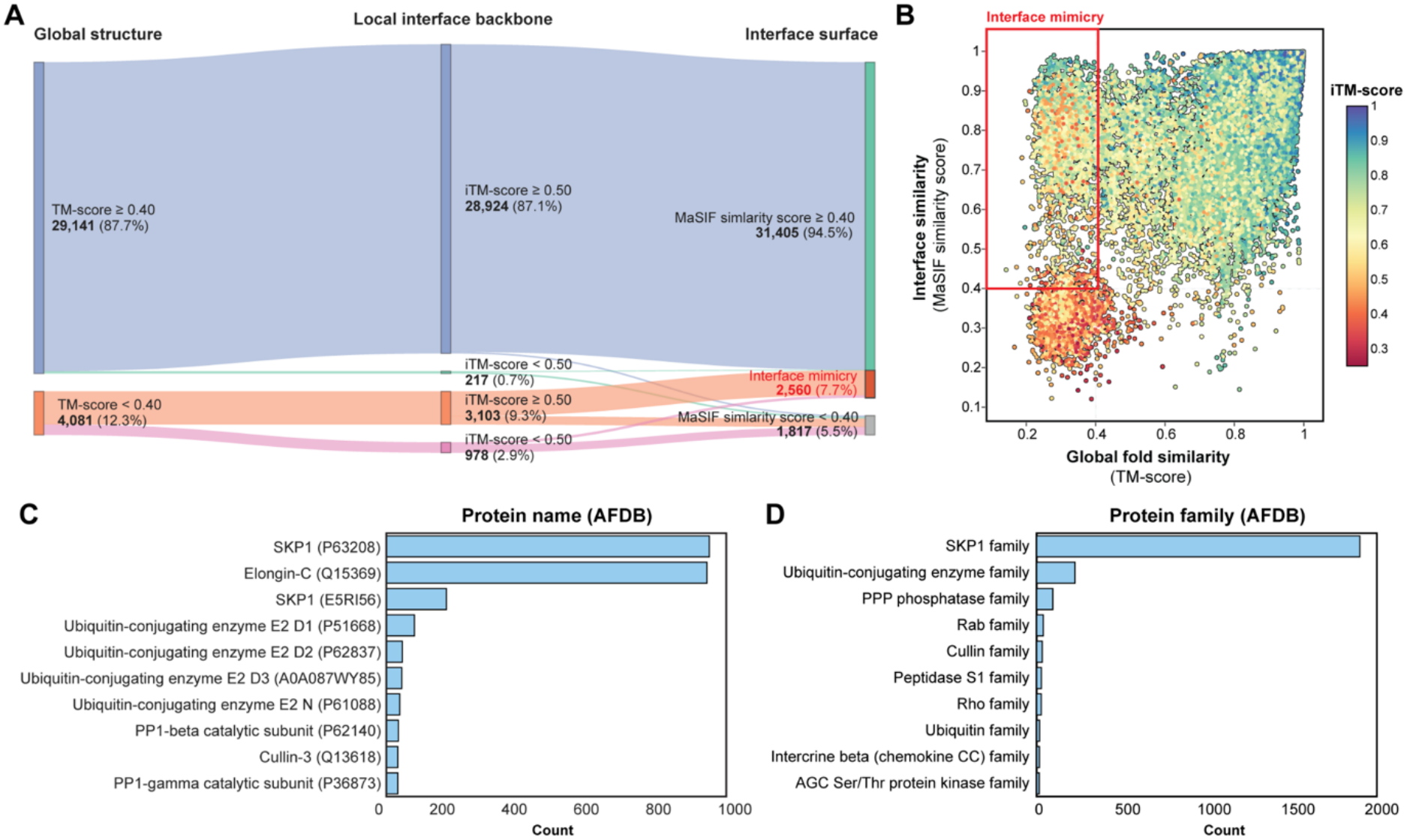
Interface mimicry analysis in the human proteome. **(A)** Sankey diagram classifying 33,222 interface pairs from AFDB by global structural similarity (TM-score threshold, 0.40), local interface backbone similarity (iTM-score threshold, 0.50), and interface surface similarity (MaSIF similarity score threshold, 0.40). Ribbon widths represent pair counts; counts and percentages are relative to all analyzed pairs. Interface-mimicry pairs, defined by TM-score < 0.40 and MaSIF similarity score ≥ 0.40, comprise 2,560 pairs (7.7% of all pairs). **(B)** Relationship between global fold similarity and interface surface similarity, with each point representing an interface pair and colored by iTM-score. The red outline marks the interface-mimicry population. **(C-D)** The ten most frequently represented shared target proteins **(C)** and protein families **(D)** among surface-similar pairs (MaSIF similarity score ≥ 0.40). Counts indicate the number of pairs associated with each target protein or family.

Interestingly, our survey identified a substantial population of interface-mimicry pairs with low global fold similarity but high local interface similarity (TM-score < 0.4 and MaSIF similarity score ≥ 0.4; **Fig. 2A, 2B,** and **S1E**). Remarkably, such pairs accounted for more than half of all cases in which proteins with low global-fold homology interacted with the same binding partner (**Fig. S1D** and **S1G**). Within this population, Skp1, a crucial component of E3 ubiquitin-protein ligase complexes^36^, stands out as one of the largest “hubs” because it interacts with various F-box proteins (**Fig. 2C-D**, **S1I**, and **S1J**). The F-box motif lacks a strict sequence consensus and occurs in proteins with diverse folds^37^; however, this result indicates that the interface pattern that engages Skp1 is highly conserved (**Fig. 3A**). The same pattern holds for Elongin C:SOCS-box and Cullin-3:adaptor interfaces (**Fig. 3B** and **3C**). As in the global analysis, most “hub” cases retained interface-backbone similarity (iTM ≥ 0.5), whereas a minority did not (**Fig. 3D-F**)

**Figure 3.**
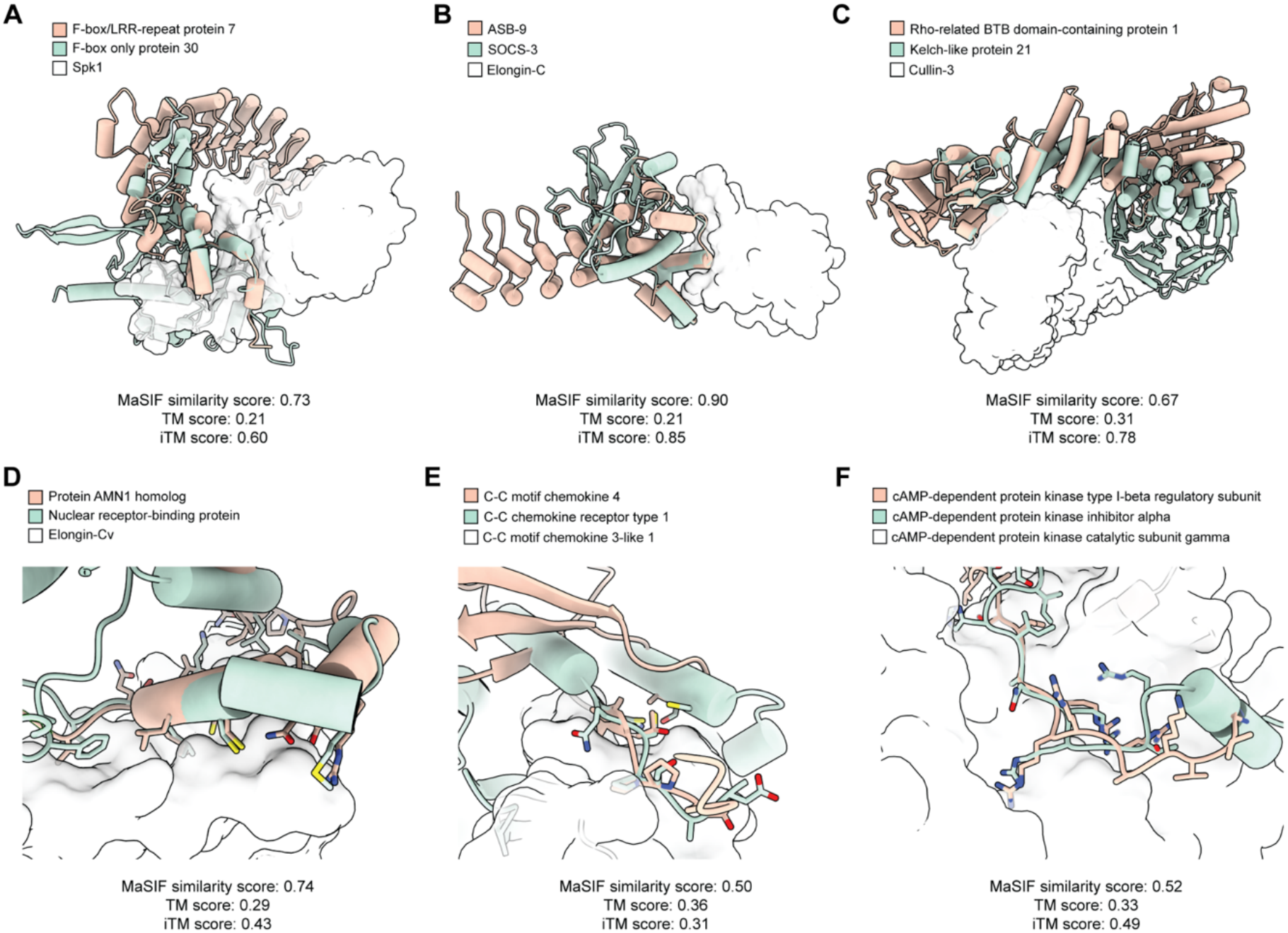
Examples of interface mimicry in the human proteome. (**A-C**) Examples of interface mimicry involving identified “hub” proteins: (**A**) F-box/LRR-repeat protein 7 (Q9UJT9) and F-box only protein 30 (Q8TB52), (**B**) ASB-9 (Q96DX5) and SOCS-3 (O14543), and (**C**) Rho-related BTB domain-containing protein 1 (O94844) and Kelch-like protein 21 (Q9UJP4). (**D-F**) Examples in which significant MaSIF surface similarity is retained despite limited interface-backbone similarity (iTM-score < 0.5): (**D**) Protein AMN1 homolog (Q8IY45) and Nuclear receptor-binding protein (Q9UHY1), (**E**) C-C motif chemokine 4 (P13236) and C-C chemokine receptor type 1 (P32246), and (**F**) cAMP-dependent protein kinase type I-beta regulatory subunit (P31321) and cAMP-dependent protein kinase inhibitor alpha (P61925).

Moreover, promiscuous interaction may arise from interfaces formed by simple motifs; the ProtVar dataset shows this more frequently than the AFDB (**Fig. S1I** and **S1J**). For example, basic-region leucine-zipper transcription factors (bZIPs) dimerize and recognize specific DNA sites, and evidence suggests that many can form coiled coils with multiple bZIP partners^38^. Similarly, SNAP-25 and intermediate filament proteins form coiled coils that support membrane trafficking and filament assembly, respectively, underscoring how minimal structural elements can mediate a wide array of functionally distinct interactions^39,40^.

Our analysis shows that surface interaction features are widely reused among proteins with low global homology across two AF2-predicted human PPI datasets, consistent with observations by others^16,19^. Among these datasets, ubiquitination and other enzymatic pathways stand out as prominent examples of such permissive organization. In these systems, interface mimicry naturally reconciles a large target space with a limited set of recognition modules.

### Discovering molecular mimicry in host-pathogen PPIs

The recurrence of similar interaction surfaces within the human interactome prompted us to test whether interface mimicry could also help identify new host-pathogen interactions. Molecular mimicry happens when pathogen proteins evolve interfaces that resemble host proteins, enabling them to hijack cellular processes^41^. Recent large-scale structural analyses of host-pathogen interactions further suggest that molecular mimicry can occur at multiple structural scales, ranging from reuse of related domains to local structured and linear motifs^42^.

Building on MaSIF’s ability to scan surfaces efficiently at the proteome scale^13^, we developed a pipeline that systematically identifies molecular mimicry in pathogens to offer insights into previously unannotated protein functions (**Fig. 4A**). A key distinction from previous approaches^42,43^ is that we aim to predict cross-species PPIs without explicitly relying on MSAs, which have poor coevolutionary signals in the host-pathogen context^44^. In this pipeline, MaSIF-mimicry first identifies pathogen protein surfaces that resemble known human PPI interfaces and performs alignment, similar to a previously reported strategy^45^. This generates an initial binding pose, which AF2 then refines and scores.

**Figure 4.**
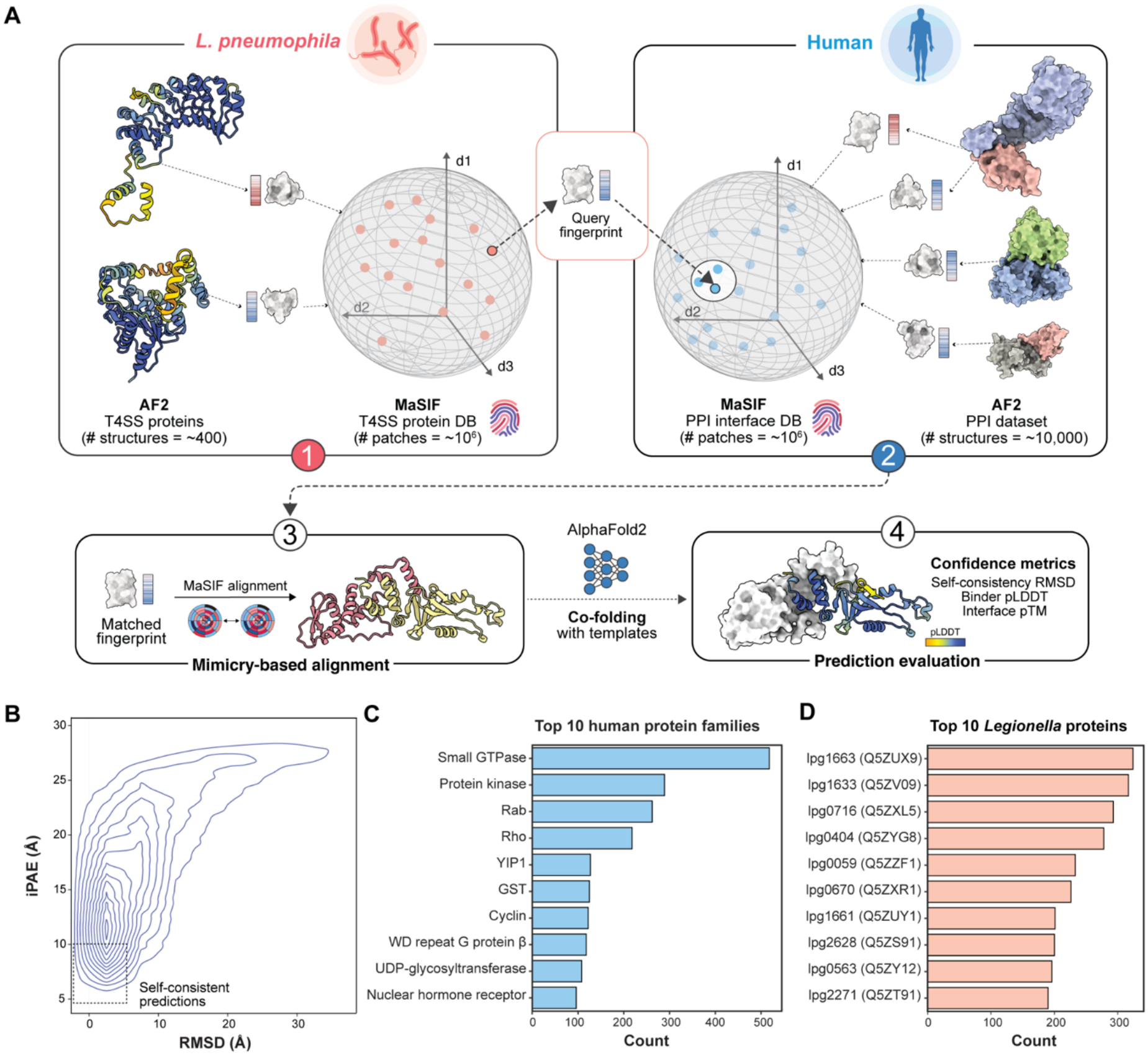
MaSIF-mimicry framework for cross-species PPI discovery. **(A)** Overview of the MaSIF-mimicry pipeline. AF2-predicted structures of 368 *L. pneumophila* T4SS proteins are preprocessed into MaSIF surface embeddings (top left; step 1) and queried against a human PPI interface MaSIF database (top right; step 2). Similar surface fingerprints are identified across databases, followed by mimicry-based surface alignment (bottom-left; step 3) and AF2 complex prediction (bottom-right; step 4). Candidate interactions are evaluated using structural confidence metrics. **(B)** Density plot showing the relationship between iPAE and RMSD. **(C)** The top 10 human protein families targeted by *Legionella* proteins among the self-consistent AF2-predicted complexes. **(D)** The top 10 *Legionella* proteins among the self-consistent AF2-predicted complexes.

This is now possible because AF2-predicted models are available for various viromes^46^ and the proteomes of pathogens of global health concern^47,48^. Among these, *Legionella pneumophila* is an intracellular pathogen that secretes more than 300 effectors into infected cells to facilitate its proliferation^21,22^. This makes *L. pneumophila* an ideal target, given the abundant cross-species PPIs that have evolved over its coevolutionary history with various hosts, including humans. Indeed, several cases of mimicry are well documented in *L. pneumophila*^49^: for example, the E3 ligase LubX engages UBE2D2 through a U-box that mimics MKRN1 (PDB: 4WZ3)^50^, and the F-box effector AnkB binds Skp1 (PDB: 5K35)^51^.

We used MaSIF-mimicry to identify other potential molecular mimicry events in *L. pneumophila.* We focused on a list of 368 effector proteins secreted by the Dot/Icm type IV secretion system (T4SS)^52^. We used MaSIF-mimicry to identify effector surfaces that resemble known human PPI interfaces in the ProtVar dataset (**Fig. S2A**). In total, we generated more than 100,000 complex decoys. We then used these decoys as templates for prediction and scoring using AF2^53^. Using previously reported filtering metrics for miniprotein binders^54^ (i.e., iPAE ≤ 10.0 and RMSD to the input MaSIF-mimicry template ≤ 5.0 Å), we narrowed down the candidates to 10,321 self-consistent *Legionella-*human protein complexes (**Fig. 4B**). These self-consistent predictions span different *Legionella* proteins targeting various human protein families (**Fig. 4C** and **4D**). The models recovered several known cases: for example, MaSIF-mimicry paired RavN, a *Legionella* E3 ligase with a contorted U-box fold^55^, with UBCH5A, UBCH5C, and UBCH6, which were reported targets of RavN^55^ (**Fig. S2A**). Beyond cross-species PPIs involved in protein degradation pathways, we also identified molecular mimicry interactions with calmodulin, GTPase, and BCAP31^56^ (**Fig. S2B**).

Encouraged by these observations, we selected eight cases in which *L. pneumophila* effectors potentially mimic human PPIs across various biological pathways for experimental validation. We tested their binding with a yeast-based protein complementation assay (DHFR-PCA) that uses growth as the readout (see **Methods**)^57^. In brief, we split methotrexate (MTX)-resistant murine dihydrofolate reductase (DHFR) into two fragments (“DH” and “FR”) and fused them to bait and prey proteins. The bait-prey interaction reconstitutes DHFR activity, enabling growth in the presence of MTX. Among the eight tested cases (**Fig. S2C** and **D**), we identified three cross-species PPIs with significantly higher area under the growth curves (AUC), comparable to *bona fide* human PPIs (**Fig. 5A-C**).

**Figure 5.**
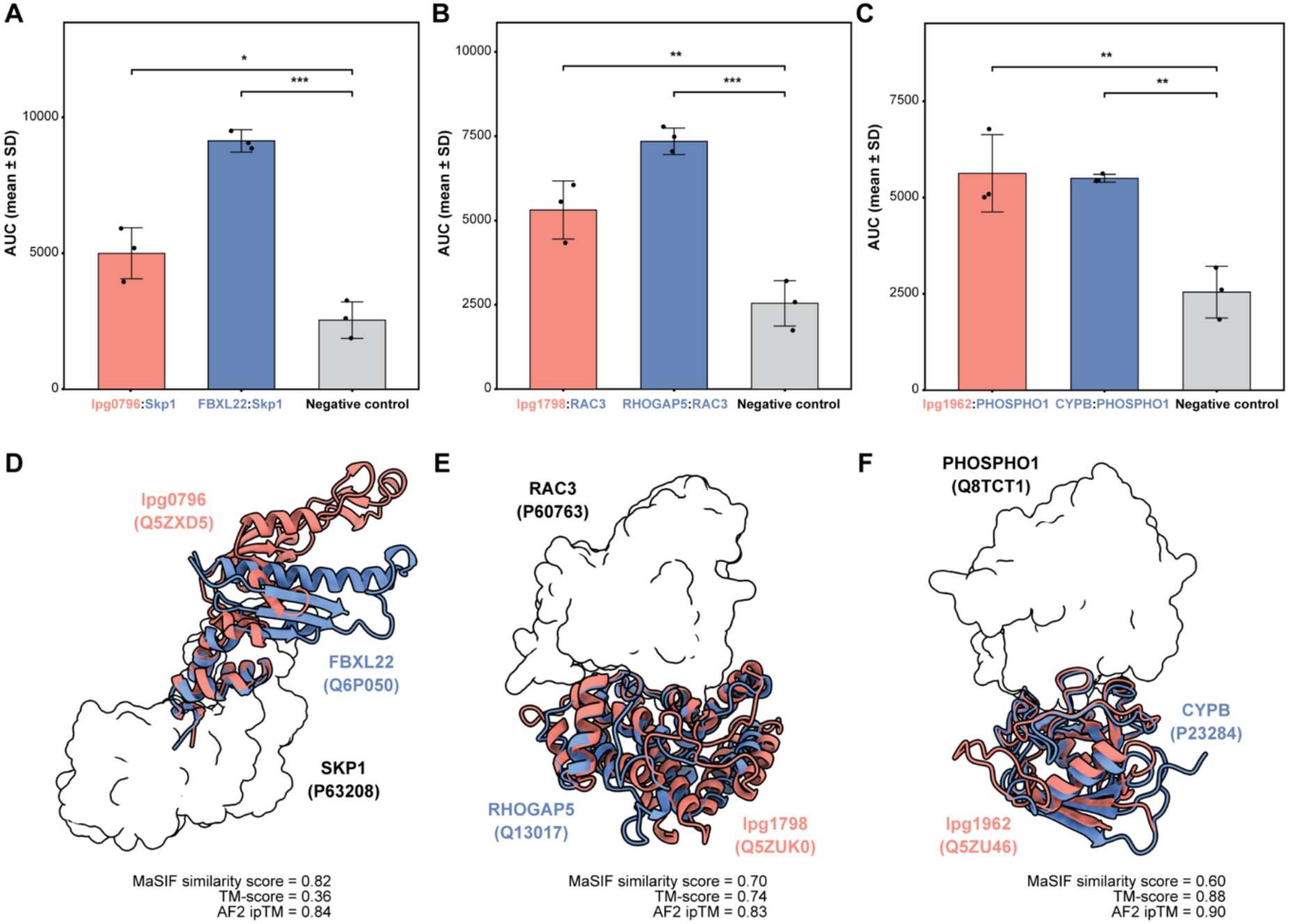
Experimental validation of predicted host-pathogen PPIs and structural mimicry. (**A-C**) *L. pneumophila*-human PPIs assessed by PCA using the area under the growth curve (AUC), with growth measured by optical density at 600 nm (OD₆₀₀). Corresponding human-human PPIs were assayed for comparison. Asterisks indicate adjusted P values for the indicated comparisons: p.adj < 0.05 (*), < 0.01 (**), and < 0.001 (***). **(D-F)** Structural models of validated interactions highlighting mimicry at the binding interface. *L. pneumophila* effectors (red) adopt surface features that recapitulate those of native human binding partners (blue) when engaging host target proteins (white), emphasizing how pathogen proteins exploit conserved PPI patterns to hijack various host cellular machinery.

Among these hits, the effector Ipg0796 exhibited pronounced surface similarity to the human F-box protein FBXL22, suggesting potential engagement with host Skp1-Cullin-F-box (SCF) ubiquitin ligase machinery. Consistent with this, interaction profiles showed robust growth signals in PCA when Ipg0796 was co-expressed with SKP1. This suggests Ipg0796 functionally mimics host F-box adapters to participate in ubiquitin-dependent processes during infection. MaSIF-mimicry predicted a binding mode that is consistent with a highly confident AF3 prediction (Cα RMSD = 4.4 Å and ipTM = 0.81; **Fig. 5D** and **S2E**).

In parallel, the effector Ipg1798 displayed surface similarity to RHOGAP5, a regulator of Rho-family GTPases. MaSIF-mimicry predicted its interaction with the RhoGTPase RAC3, which was supported by PCA (**Fig. 5B**). Interestingly, AF3 prediction with the default template and MSA settings produced a substantially different binding pose from the mimicry-guided model (Cα RMSD = 45.6 Å; **Fig. S2F**). This difference highlights a specific case where surface-derived structural priors and MSA-based co-folding yield distinct interaction models for protein pairs.

A third effector, Ipg1962, showed structural similarity to the human peptidyl-prolyl isomerase CYPB, including a conserved cyclophilin PPIase core. MaSIF-mimicry predicted that Ipg1962 could engage PHOSPHO1 through an interface resembling that of CYPB in the predicted CYPB:PHOSPHO1 complex, and PCA showed a robust Ipg1962:PHOSPHO1 interaction, comparable to the CYPB:PHOSPHO1 control (**Fig. 5C**). Although the MaSIF-mimicry and AF3 models showed similar binding poses (Cα RMSD = 4.0 Å), AF3 assigned low confidence to the interaction (ipTM = 0.31; **Fig. S2G**). These results identify PHOSPHO1 as a candidate host target of Ipg1962; whether this interaction alters PHOSPHO1 activity or contributes to infection remains to be established.

Together, these results demonstrate that *L. pneumophila* effectors establish cross-species PPIs by recapitulating the interaction surfaces of human protein counterparts. Interestingly, our experimental assay validated interactions with human proteins and pathways involved in promiscuous interactions within the human proteome, as identified by the interface mimicry survey we performed using ProtVar (**Fig. S1G** and **S1H**). These observations suggest the possibility that host interfaces capable of accommodating diverse endogenous partners may also provide accessible routes for pathogen engagement.

### Degrons show distinct levels of mimicry prevalence within the human proteome

Based on our analysis, protein degradation is one of the main biological systems in which many “hub” proteins participate across various pathway interactions. Among these, cereblon (CRBN) stands out as a highly promiscuous E3 ligase in the presence of MGD drugs^26,27^. MGDs induce interactions between the CRL4 E3 ubiquitin ligase substrate receptor and a neosubstrate. For CRBN, interactions with many characterized neosubstrates are mediated through engagement of a conserved structural motif, termed the G-loop motif, despite the absence of a shared sequence motif.

We previously used MaSIF-mimicry to identify CRBN-pomalidomide binders and validated predictions against Ikaros (IKZF1) zinc-finger 2 (ZF2) in GluePCA, a deep-sequencing version of DHFR-PCA^13^. Notably, IKZF1 ZF2 and another neosubstrate, ZNF692 ZF4, share the same backbone, yet their sequences differ^25^. Interestingly, when using the ZNF692 ZF4 interface as the query patch with MaSIF-mimicry, we found significantly more intracellular, non-ZF hits (MaSIF similarity score > 0.45 and TM-score < 0.5; **Fig. 6A** and **6B**). Additionally, the ZNF692 ZF4 interface appears better represented among ZFs that interact with CRBN-pomalidomide; compared with the IKZF1 ZF2 interface, similarity to the ZNF692 ZF4 interface showed better discriminative power for identifying previously reported single ZF binders^13^ from non-binders (**Fig. 6C**).

**Figure 6.**
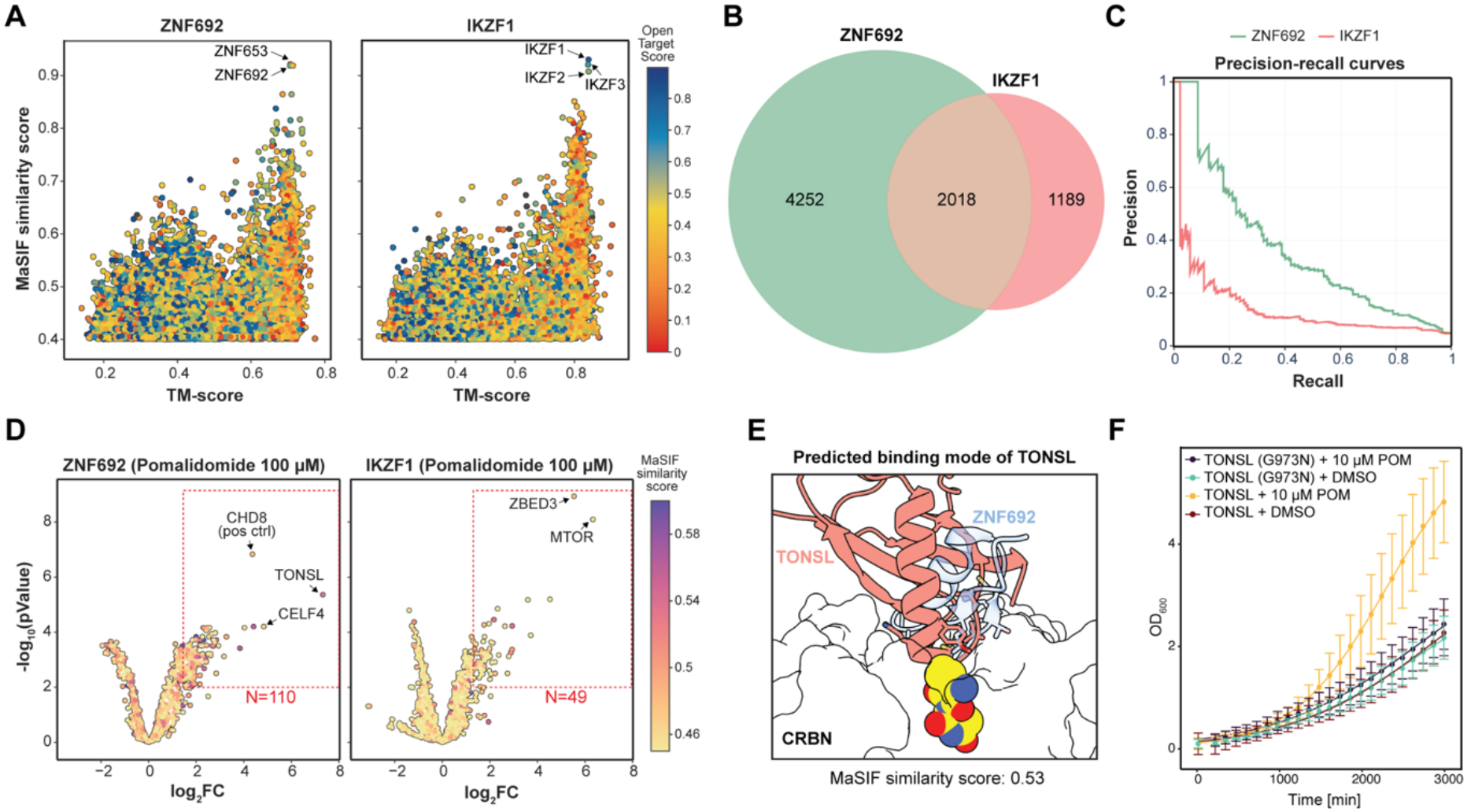
MaSIF-mimicry shows varying mimicry prevalence levels of ZNF692 and IKZF1 within the human proteome. **(A)** Relationship between MaSIF similarity score and structural TM-score for identified computational hits using ZNF692 ZF4 (left) and IKZF1 ZF2 (right) as queries, respectively. Points are colored by Open Targets association score. **(B)** Overlap of high-confidence, non-homologous, intracellular interface matches (MaSIF score ≥ 0.45, TM-score < 0.5) between ZNF692 ZF4 and IKZF1 ZF2, with the number of hits highlighted. **(C)** Precision-recall curves for predicting previously identified ZF binders^13^ using MaSIF similarity scores to the ZNF692 ZF4 and IKZF1 ZF2 interfaces, respectively. **(D)** *Bonsai* library GluePCA results for ZNF692 ZF4 and IKZF1 ZF2^13^ upon pomalidomide treatment (100 μM). Binding proteins (log_2_FC@100 μM > 1.5, log_2_FC@100 μM – log_2_FC@0.1 μM ≥ 1.3, and – log_10_(p-value) > 2) are highlighted, showing enrichment of pomalidomide-dependent CRBN-binding constructs (N indicates the number). **(E)** Structural model of the predicted ternary complex for TONSL (colored in red), illustrating convergent binding modes despite low local structural similarity to the query structure of ZNF692 ZF4, which is shown as a transparent model colored in blue. Quantitative MaSIF similarity scores are shown below. (**F**) Validation of TONSL with an interface-KO mutation (G973N) and without the presence of pomalidomide.

To further demonstrate this, we tested a ZNF692 ZF4 library of the top 2,000 candidates, excluding 703 overlapping hits from the original IKZF1 ZF2 library in our previous study. Among those excluded, 3 positive binders–LIMS1, RYR2, and ZBED3–are common to both libraries. All candidates were tested as 87-aa minimal subdomains (*bonsai* library)^13^ for their dose-dependent binding (**Fig. S3A**; see **Methods** for binding thresholds). Consistent with our computational results, which showed that ZNF692 ZF4 mimicry candidates had an overall higher similarity score than IKZF1 ZF2, experimental validation also yielded significantly more binders (N=110; 110 unique proteins; **Fig. 6D** and **Table S1**) than for IKZF1 ZF2 (N=49; 48 unique proteins). These newly identified binders engage CRBN-pomalidomide through diverse interface structures, with a significant portion bypassing the signature G-loop (**Fig. S3C**). Interestingly, a few proteins identified as mimics of both ZNF692 ZF4 and IKZF1 ZF2, including TONSL, CELF4, BRAP, PABP2, and CHD8 (included as a positive control), showed much higher binding activity; the same pattern applies to the IKZF1 ZF2 library (**Fig. S3D** and **S3E**). As with the previous library, we also identified candidates spanning diverse protein families and participating in various biological processes (**Fig. S3F** and **S3G**). Among them, TONSL, an oncogenic target with significant therapeutic value in lung, breast, ovarian, and stomach tumors^58,59^, showed the highest binding activity by GluePCA. TONSL is predicted to interact with CRBN via a helical G-loop interface (**Fig. 6E**). Using single-clone GluePCA, we validated fragment-level TONSL interaction, which showed dose-dependency and G-to-N mutant-ablated binding **(Fig. 6F)**.

Thus, this evidence indicates that interface divergence results in ZNF692 ZF4 having more mimics than IKZF1 ZF2 in the human proteome. However, despite their differences, IKZF1 ZF2 and ZNF692 ZF4 are both highly connected “hubs” in the human proteome, with computational analyses finding thousands of similar hits for both. The prevalence of G-loop-like interfaces in the proteome allows CRBN-MGD to access a broad repertoire of structurally compatible neosubstrates, thereby creating an intrinsic potential for promiscuous recruitment.

To investigate this further, we performed proteome-wide mimicry analyses for other available degron interfaces. For CRBN’s neosubstrates, although these structures vary widely in global folds and local secondary structures at the interface, many show markedly high hit counts (**Fig. S4A**). Additionally, interfaces that engage pomalidomide and lenalidomide show substantial overlap in mimicry hits (**Fig. S4B**). In contrast, CRBN–FPFT-2216 neosubstrates show fewer hits and less overlap, suggesting higher specificity than pomalidomide (**Fig. S4C**).

For other neosubstrates of CRBN, such as GSPT1, VAV1, PDE6D, and PPIL4, as well as the neosubstrates of other E3 ligases, including CDO1 for VHL (PDB: 8VLB)^60^ and RBM39 for DCAF15 (PDB: 6PAI)^61^, MaSIF-mimicry managed to recover a much lower number of hits with lower MaSIF similarity score distributions from the proteome (**Fig. S4A, S4D, S4E, S4G**, and **S4H**). Notably, compared with pomalidomide, the compounds that induce degradation of these proteins also have more side-chain interactions and larger interface areas, as demonstrated by their higher buried solvent-accessible surface area (SASA) with the binding proteins (**Fig. S4I**). Hence, the lower frequency of interface mimicry and larger interaction footprint with the MGDs could explain the improved specificity of these compounds (**Fig. S4F**).

Overall, these analyses highlight the interplay between the prevalence of degron mimicry within the human proteome and the selectivity conferred by the chemical compound.

### MaSIF-mimicry produces high-quality templates for co-folding ternary complexes

MG-induced ternary complexes pose a stringent challenge for co-folding models^7,9^. In co-folding models, MSAs or structural templates help approximate the energy landscape’s global minimum, bypassing the challenging global optimization problem^53^. Because the PPI is chemically induced, the interacting proteins generally lack a shared evolutionary history and consequently provide little or no paired coevolutionary information. Concurrent studies addressed this by performing co-folding using poses generated by physics-based docking as templates^62,63^. Similarly, we tested whether MaSIF-mimicry could supply the missing structural prior by recapitulating related surface geometries from known interactions and using the generated poses as co-folding templates (**Fig. 7A**).

**Figure 7.**
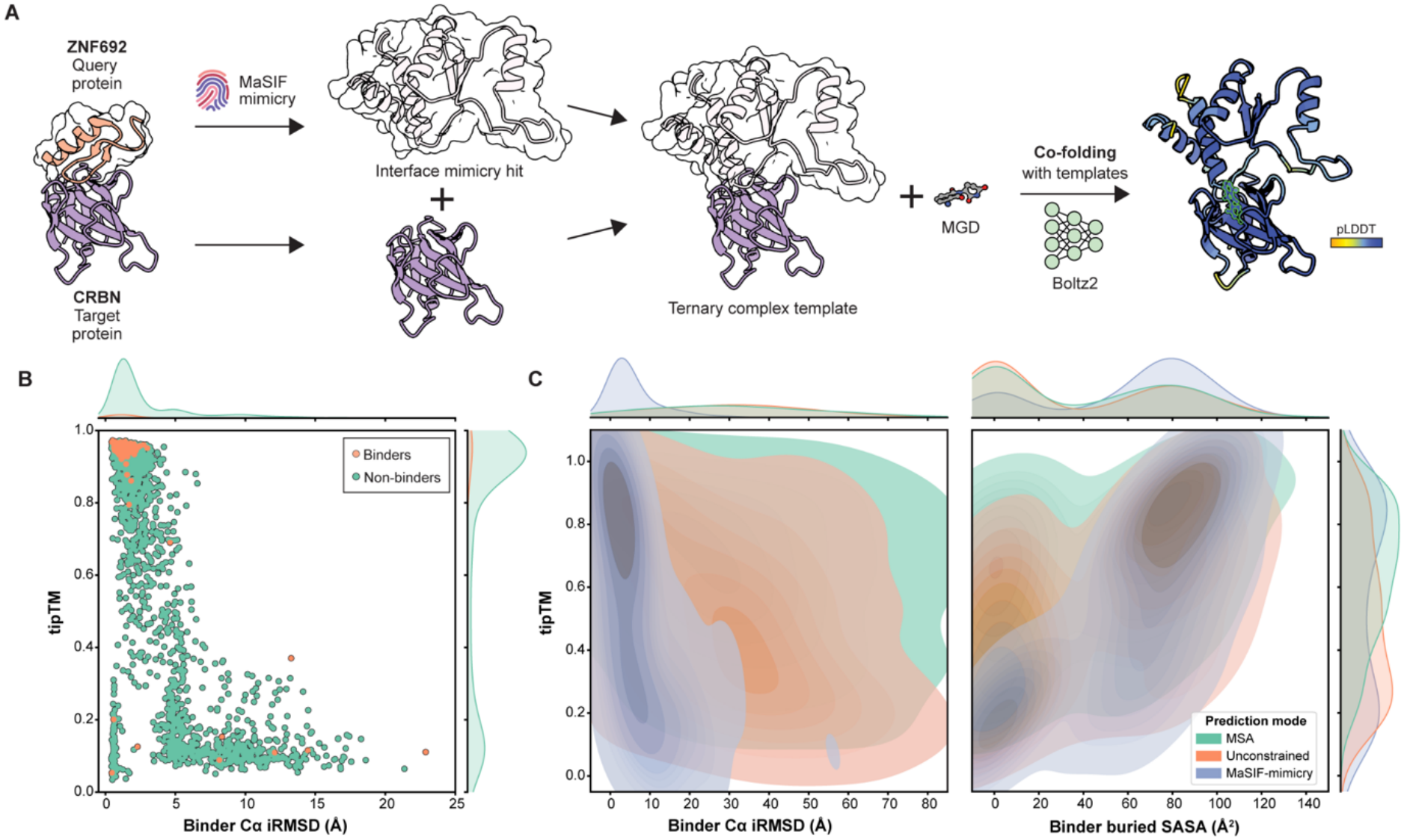
Co-folding-based modeling of ternary complexes using MaSIF-mimicry templates. (**A**) Schematic of using complexes generated by MaSIF-mimicry as templates for Boltz-2 predictions. (**B**) Relationship between the tipTM score and binder’s Cα iRMSD in the Single-ZF library when using MaSIF-mimicry-predicted poses aligned to ZNF692 as templates. (**C**) Relationships between tipTM and binder’s Cα iRMSD (left panel) as well as between tipTM and binder’s buried SASA with the ligand pomalidomide (right panel) for predictions generated using three different modes across all binders (49+110) identified in the IKZF1 and ZNF692 bonsai libraries. Two panels shared the same legend and y-axis (tipTM).

To explore this, we used Boltz-2^64^ to generate predictions using poses obtained from MaSIF-mimicry alignments as templates. To represent the confidence of the ternary complexes, we computed a ternary-interface-predicted TM (tipTM) score–the geometric mean of ipTM scores for the interactions between CRBN and the binder candidates, as well as between pomalidomide and the binder candidate. Interestingly, in the single-ZF library and across both *bonsai* libraries, when providing the whole complex as the template (i.e., forcing the backbone of the predicted complex to be within 5 Å of the MaSIF-mimicry inputs; see **Methods**), we observed that experimentally validated binders were strongly enriched among predictions that remained consistent with the MaSIF-mimicry pose and received high ternary-interface confidence after co-folding (**Fig. 7B**, **S5A**, and **S5D**): for example, using tipTM > 0.8 and iRMSD ≤ 5 Å as a joint criterion retained 135 of 146 binders (92.5%) while removing more than 1/3 of experimentally negative candidates, indicating that Boltz-2 can effectively triage MaSIF-mimicry candidates while preserving high sensitivity.

For the identified binders in the two *bonsai* libraries (49 from the IKZF1 library and 110 from the ZNF692 library), we compared this strategy with predictions using templates from individual chains without inter-chain pairwise template information (unconstrained) or MSAs only. We observed that Boltz-2 generated significantly more high-quality predictions when using the MaSIF-mimicry-derived complex as a template. In particular, among the 6 previously reported binders identified in the IKZF1 *bonsai* library, Boltz-2 confidently predicted binding to CRBN-pomalidomide for 5, including ZBED3, CHD7, HNRNPD, MYH9, and NEK2 (**Fig. S5A**). In contrast, predictions generated using MSAs or individual-chain templates without interchain constraints showed lower confidence and diverged more substantially from the MaSIF-mimicry-derived orientations (**Fig. 7C**). These predictions also formed fewer contacts between pomalidomide and the candidate binder, as measured by ligand-binder buried SASA. Across predictions, higher tipTM scores were associated with larger interfaces, indicating that higher-confidence MaSIF-templated models coincided with a more extensive ligand-mediated ternary interface. Thus, MaSIF-mimicry-derived poses provide structural priors that enable Boltz-2 to generate higher-confidence, ligand-engaged ternary-complex models than MSA-based prediction or individual-chain templates alone.

One particularly interesting case is mTOR. We identified mTOR as a hit using both IKZF1 and ZNF692 as queries. However, the pose predicted using IKZF1 as the query differs from that predicted using ZNF692; the crystal structure of mTOR bound to CRBN is consistent with the latter (**Fig. S5B** and **S5E**), albeit with a different compound. Interestingly, Boltz-2 predicts mTOR binding to CRBN-pomalidomide with high confidence only when using the pose that is consistent with the crystal structure, which is not included in Boltz-2’s training dataset^64^ (**Fig. S5C** and **S5F**). In this case, Boltz-2 preferred the correct binding mode, assuming mTOR interacts with CRBN-pomalidomide the same way as in the crystal structure. This suggests that Boltz-2 can discriminate correct binding modes from incorrect ones.

## DISCUSSION

Overall, our study demonstrates how local interface similarity can be used to discover candidate protein interactions and guide co-folding models without relying on co-evolutionary information. The proteome-wide analysis provides a biological basis for this strategy, revealing recurring molecular-recognition features across a range of structural scales. Most surface-similar interfaces showed substantial interface-backbone similarity, consistent with the observations that pre-existing domains are repeatedly reused and recombined in new protein contexts^20^, whereas a smaller subset retained significant surface similarity despite limited backbone correspondence. Across two predicted human interactomes, AFDB and ProtVar, a substantial fraction of proteins engaging the same target site shared similar interfaces despite low global-fold similarity (**Fig. 2A** and **S1E**). However, these similar interfaces do not appear uniformly distributed across biological systems; this is particularly evident in systems where many proteins must engage a limited set of conserved interaction modules (**Fig. 2C, 2D, S1I,** and **S1J**). In the protein-degradation pathway, numerous substrate receptors are funneled through invariant adaptor proteins–most notably Skp1 and Elongin C (**Fig. 3A-C**)–which act as architectural bottlenecks connecting diverse receptors to shared ubiquitination machinery^65^. Related organizational principles operate in other signaling systems. A relatively small number of PPP-family serine/threonine phosphatase catalytic subunits engage numerous regulatory proteins and substrates through combinatorial assembly into holoenzymes and recognition of short docking motifs^66–71^. Similarly, Rho-family GTPases expose conserved switch regions that are recognized by structurally diverse regulators and effectors^72,73^. These systems may therefore favor permissive local recognition features that accommodate diverse partners and promote convergent interface solutions.

The extensive reuse of interaction surfaces within the human interactome suggests that many proteins are evolutionarily optimized to support promiscuous interactions with limited complexity, enabling scalable regulation across the human interactome. While this architecture supports efficient cellular regulation, it may also suggest pathogens can readily evolve to engage with these interfaces^74^. For example, ubiquitination pathways are frequent targets of pathogen subversion^75–77^, and recent virome-wide analyses have revealed diverse viral strategies for accessing host Cullin-RING ligases, ranging from reuse of canonical interaction motifs to noncanonical recruitment of host adaptor proteins^78^. Interactions involving simple motifs such as bZIPs and short linear motifs are also exploited by viral proteins to control cellular transcriptional activities^79–81^. In addition, small GTPases promote bacterial survival by creating intracellular niches favorable for replication^82^.

These observations motivated our search for cross-species PPIs in *L. pneumophila*. Mimicry-guided discovery identified three experimentally supported interactions involving host proteins associated with ubiquitination, GTPase regulation, and phosphatase signaling (**Fig. 5A-F**). These findings support a model in which host interfaces that accommodate diverse endogenous partners also provide accessible routes for pathogen engagement. However, the functions of these interactions during infection remain to be established.

The CRBN results reveal a related consequence for chemically induced interactions: the prevalence of compatible surface patterns may influence the size of the neosubstrate pool accessible to an MGD. Although the IKZF1 and ZNF692 degron interfaces share similar backbones, ZNF692 interface mimics were substantially more prevalent across the human proteome (**Fig. 6A** and **6B**). Consistent with this difference, the ZNF692 *bonsai* library produced more pomalidomide-dependent CRBN-binding constructs than the IKZF1 *bonsai* library (**Fig. 6D**). We previously showed that interface size and the compound’s relative contribution to ternary-complex formation are key determinants of substrate specificity^83,84^. Here, we identify degron mimicry as an additional factor: CRBN-MGD complexes that engage degrons with highly prevalent mimics in the human proteome may be intrinsically predisposed to recognize multiple protein partners with structurally similar interfaces. In such cases, the compound adds a layer of discrimination by selectively stabilizing only a subset of these otherwise compatible interactions. MGD specificity may therefore emerge from the balance between the prevalence of degron mimicry and the selectivity imposed by compound-mediated interactions, with degrons having more mimics in the human proteome requiring greater chemical discrimination to achieve selective degradation.

An important implication of our study is that surface retrieval and co-folding address different stages of interaction prediction. Across host-pathogen and chemically induced interactions, MaSIF-mimicry searches proteome-scale surface space and proposes candidate partners with approximate interchain orientations, reducing the global search problem. Co-folding can then assess whether these proposed geometries remain compatible after optimizing the full interface. Our results suggest that surface retrieval can provide the global interaction hypothesis, whereas co-folding evaluates and locally refines its compatibility (**Fig. 7A-C**). Theoretically, this pipeline can be further extended for virtual screening of MGDs once a target, such as TONSL, and its corresponding binding pose are identified (**Fig. 6E**); the variable in this case is the MGD instead of the binding candidate protein.

Together, our findings support a model in which protein-interface space contains recurrent recognition patterns operating across multiple structural levels. These patterns can provide access to shared interaction partners in endogenous networks and can also be exploited in pathogen- or chemically induced interactions. Importantly, our proteome-scale surface retrieval approach using MaSIF-mimicry can identify candidate partners and propose approximate interaction geometries, and follow-up co-folding evaluates and refines their compatibility in the context of the complete complex. This combination provides a route from a known interaction to candidate partners and experimentally testable structural models even when detectable sequence homology or paired evolutionary coupling is absent.

## METHODS

### Benchmarking MaSIF-mimicry on the Dimer597 dataset

MaSIF-mimicry was adapted from MaSIF-seed as described previously^13^. Its performance on classifying interfaces based on similarity was evaluated using the Dimer597 PPI benchmark dataset^32^ and compared with iAlign, PiMine, and I2I-SiteEngine. Interface pairs were classified as positive or negative according to the benchmark annotations based on their biological relevance. 250 out of 373 positive pairs that did not involve the MaSIF training dataset were selected to prevent leakage, and all 176,875 negative pairs were retained, producing an evaluation set of 177,125 pairs. The results from iAlign, PiMine, and I2I-SiteEngine for the selected pairs were directly obtained from the previous study^31^.

For MaSIF-mimicry, surface patches centered on the interfaces were compared for each PPI pair. Candidate patch pairs were first filtered by a Euclidean distance of 1.5 between the descriptors of the patch centers, and the retained candidates were then aligned. For each valid alignment, the MaSIF similarity score was calculated as previously described^13^. A heuristic MaSIF similarity threshold of 0.40 was retained for candidate surface-mimicry searches as a permissive candidate-generation criterion, with candidates subjected to subsequent structural and experimental evaluation. This threshold corresponds to 60 contributing points (point cloud registration fitness ∼0.3) at an effective descriptor distance of 1.33, or 100 points (point cloud registration fitness ∼0.5) at an effective descriptor distance of 1.75.

### Interface mimicry in human interactome

#### 1. PPI pair selection

The ProtVar dataset comprised 108,851 predicted protein-protein complex structures with pDockQ scores ≥ 0.23. Complexes were filtered to retain interfaces containing at least 20 residues on each protein chain. For the AFDB dimer dataset, only human hetero– and homodimer complexes with minimum pDockQ2 of 0.23 and ipSAE of 0.6 were selected for analysis. In total, 10,610 complexes (5,791 heterodimers and 4,819 homodimers) passed this quality threshold. Comparisons were restricted to pairs of complexes in which the interaction partners opposite the interfaces of interest corresponded to the same protein, as determined by their UniProt accession.

To ensure that the two complexes engaged a comparable region of the shared interaction partner, only complex pairs for which the interface-residue sets on the shared protein overlapped by at least 70% were included in the interface-mimicry analysis. In total, 51,288 PPI pairs in ProtVar and 38,160 PPI pairs in AFDB were selected for evaluation.

#### 2. Complex alignment and interface similarity measurement

PPI interfaces were compared using a surface-based alignment procedure supplemented with residue-level and global structural similarity measures. For each pair of complexes, the shared interaction partners were first structurally superimposed using Biopython’s CEAligner. The resulting rigid-body transformation was applied to the corresponding binding partner and its molecular surface. Candidate interface-patch correspondences were identified by nearest-neighbor matching between surface vertices annotated as interfacial on the two binding proteins and the shared target. Only pairs of interface vertices separated by no more than 3.0 Å following superposition of the shared partners were retained as candidate patch centers.

Each pair of candidate patches was subsequently evaluated using MaSIF surface alignment, and its surface similarity was quantified using a MaSIF similarity score, as described previously^13^. To prevent local surface refinement from generating an orientation incompatible with binding to the shared interaction partner, the displacement of the shared partner was evaluated using the Cα atoms of interface residues common to the two complexes. Candidate alignments with an iRMSD greater than 10.0 Å were discarded. Among the remaining candidates, the highest MaSIF similarity score was used to represent the interface similarity between the two non-shared interaction partners. In total, alignment results for 50,100 PPI pairs in ProtVar and 33,222 PPI pairs in AFDB were recorded for analysis.

#### 3. Additional interface and structural comparisons

Global structural similarity (TM-score) between the two non-shared interaction partners was assessed using US-align. Interface similarity was independently evaluated using iAlign with non-sequential interface alignment and IS-score–based evaluation. Protein chains and interfaces containing fewer than five residues were excluded, and interfacial contacts were defined using a 10.0 Å distance cutoff. The resulting IS-score and interface TM-score (iTM-score) were recorded.

### Molecular mimicry search in *L. pneumophila*

#### 1. *L. pneumophila* MaSIF database

Structural models of 368 effector proteins secreted through the type IV secretion system (T4SS) of *L. pneumophila* were obtained from the AFDB. The models were divided into structured domains and converted into molecular-surface representations to build a MaSIF-search database, as described previously^13^.

#### 2. Cross-database searches for molecular mimicry

Surface-similarity searches were performed between the *L. pneumophila* effector database and the human PPI interfaces in ProtVar. *Legionella* effector domains were used as queries, and human ProtVar interfaces were used as search targets. When a ProtVar complex contained two eligible protein chains, the interface presented by each chain was evaluated independently.

Candidate patch centers were sampled across each *Legionella* molecular surface while reducing redundancy between overlapping surface patches. Starting at each unvisited surface vertex, vertices in its local neighborhood were marked as covered so subsequent patch centers did not represent substantially overlapping regions. The default downsampling parameter was 5 neighboring vertices. Candidate centers could also be filtered by their predicted interface-propensity scores (*iface*). For the human PPI structures, candidate patch centers were restricted to the interface vertices represented in the ProtVar interface database.

To reduce the number of surface alignments, the MaSIF descriptors of the selected *Legionella* and human patch centers were first compared using Euclidean distance. Only patch pairs with a descriptor distance below 1.2 were passed to the alignment stage. Each retained *Legionella* patch was then aligned to its candidate human interface patch using MaSIF-based surface registration. The resulting rigid-body transformation was applied to the *Legionella* molecular surface and atomic structure, and a MaSIF similarity score was calculated for the aligned patches. Alignments with a MaSIF similarity score of at least 0.4 were retained for subsequent evaluation.

#### 3. Template-guided co-folding with AF2

For each retained MaSIF alignment, the original human binding partner was removed from the PPI complex. The transformed *Legionella* effector and the remaining human target protein therefore defined the binding pose for a putative cross-species complex. These MaSIF-derived complexes were used as structural templates for AF2 prediction of the corresponding *Legionella*-human protein complexes. Only the first 2 template-based AF2 models were used for prediction. The AF2 predictions were finally evaluated in comparison with the MaSIF-derived binding poses. The model with the lowest RMSD between the prediction and input template when target proteins are aligned is chosen for analysis. Predictions were selected for further inspection if they were consistent with the proposed binding mode, with a binder RMSD ≤ 5 Å and iPAE ≤ 10 Å.

#### 4. Predicting cross-species PPIs with AF3

For comparison, structural models of the predicted interacting partners for the cases demonstrated in **Fig. 5D-F** were also generated using AF3 with the default settings, with template and MSA, on the official AlphaFold server (alphafoldserver.com).

### Proteome-wide mimicry search for degron interfaces

Structural models of neosubstrates that bind to CRBN, DCAF15, and VHL were selected to perform a proteome-wide search for neosubstrates with a G-loop degron interface, including Ikaros (PDB: 6H0F), ZNF692 (PDB: 6H0G), GSPT1 (PDB ID: 6XK9), Ck1α (PDB: 5FQD), NEK7 (PDB: 9NFQ), mTOR (PDB: 9NGT), PPIL4 (PDB: 9DWV), and PDE6D (PDB: 9DWW). The query patches were limited to the nearest 5 patches to the central glycine residues. For neosubstrates that lack a G-loop, including VAV1 (PDB: 9NFR), CDO1 (PDB: 8VLB), and RBM39 (PDB: 6PAI), the query patches were limited to the 5 patches closest to the atoms nearest the center of the interfaces. The MaSIF-mimicry searches were performed as previously described^13^. For downstream analysis and candidate selection for experimental validations, hits with fewer than 80% of residues predicted to be intracellular by DeepTMHMM^85^ were removed.

### Boltz-2 prediction of ternary complexes

To evaluate candidate ternary complexes generated by MaSIF-mimicry using an independent structure-prediction framework, ternary complexes were modeled with Boltz-2. Candidate proteins from both IKZF1 and ZNF692 libraries were tested. In both cases, CRBN residues 319-425 were extracted from the target structures (PDB: 6H0F and 6H0G) and used as the receptor sequence and structural template. Truncated sequences in the *bonsai* library were used as the candidate protein sequences.

Hence, Boltz-2 input files contained three molecular components: the CRBN target sequence (residues 319-425), the selected candidate binder sequence, and the ligand pomalidomide specified by its SMILES representation. Predictions were performed under different constraint modes and are detailed below. Predictions were generated using the command with default model settings unless otherwise specified.

#### Mode 1: Using MaSIF-mimicry generated poses as templates

Transformed candidate structures were first obtained from the MaSIF-mimicry output. For each candidate, the CRBN target region and transformed protein structure were first assembled into a common PDB file while retaining their original internal coordinates. MSAs were turned off by setting the MSA input for both protein chains to empty. The complex was used as the prediction template, with the *force* option enabled and a threshold of 5 Å.

#### Mode 2: Unconstrained prediction with templates for only individual chains

The CRBN and candidate protein were provided as separate template entries, with each template restricted to its respective protein chain. This eliminates the interchain contacts provided by MaSIF-mimicry in the templates; therefore, Boltz-2 had to determine the candidate protein’s placement relative to CRBN and pomalidomide rather than inheriting it from a preassembled interchain configuration. This retained structural information about the individual protein components while preventing the input structure’s relative orientation of the two proteins from being imposed as a template for the predicted complex.

#### Mode 3: MSA-based prediction

As an additional baseline, ternary complexes were predicted using Boltz-2 with MSA but without any structural templates. The CRBN target sequence, candidate protein sequence, and pomalidomide ligand were supplied as independent molecular components. No protein template structures or predefined relative orientations between CRBN and the candidate protein were provided. Instead, MSA generation was enabled using the default mmseqs2 server (*--use_msa_server*) with the default “greedy” pairing strategy, allowing evolutionary sequence information to be incorporated during structure prediction. Consequently, this condition tested whether Boltz-2 could recover the MG-induced interaction from sequence and evolutionary information alone, without access to either the MaSIF-mimicry-predicted interaction geometry or individual-chain structural templates.

After prediction, in all 3 modes described above, the ternary interface predicted TM score (tipTM) was calculated as the geometric mean of the directional pairwise ipTM scores from CRBN to the candidate binder and from pomalidomide to the candidate binder as follows:

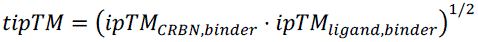

### Mapping Open Targets score

To annotate MaSIF-mimicry–identified proteins with their disease relevance, we mapped each protein to gene-disease association scores from the Open Targets Platform. Open Targets disease, target, and direct overall association datasets were obtained from the Open Targets bulk data release. For each Ensembl target gene, we retained the disease association with the highest overall direct association score, such that each target was represented by a single maximum Open Targets score. The corresponding disease identifier was linked to the Open Targets disease annotation table to retrieve the disease name and description.

Open Targets target annotations were then used to map Ensembl target identifiers to UniProt protein accessions. Each UniProt accession was assigned the maximum Open Targets association score of its corresponding Ensembl target, together with the associated disease annotation. These UniProt-level annotations were subsequently matched to proteins identified by the MaSIF-mimicry pipeline. Proteins without a mapped Open Targets disease association were assigned a score of 0 and no disease annotation.

### Ligand buried surface area calculation

Solvent-accessible surface area (SASA) was calculated with the Shrake-Rupley algorithm implemented in *Bio.PDB.SASA.ShrakeRupley* using the default Biopython parameters. SASA was calculated for the isolated target (i.e., E3 ligases), binder (i.e., neosubstrates), and ligand (i.e., MGDs) as well as for the reconstructed full and binary complexes. Component-specific SASA in each complex was obtained by summing the atomic SASA values assigned to that component.

The surface buried upon complex formation was calculated as the difference between the SASA of an isolated component and its SASA in the corresponding complex:

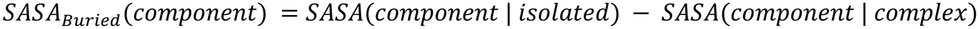

For a two-component interface, the total buried surface was calculated as the sum of the one-sided buried areas of the two interacting components. All SASA values are reported in Å².

### Yeast Strain

Here, the same strain as used in our previous study^13^ was used for all experiments: the BY4742 (MAT α his3Δ1 leu2Δ0 lys2Δ0 ura3Δ0) yeast strain with an integrated ADH promoter-driven DDB1ΔB.

### Media and buffer recipes

– YPAD (1 L): 50 g/L YPAD Broth ready to use (Formedium #CCM1010), filter-sterilized.
– SC-Ura (1 L): 6.7 g/L Yeast Nitrogen Base without amino acids (Formedium #CYN0410), 20 g/L D(+)-Glucose (Formedium #GLU04), 0.77 g/L CSM Single Drop-out –Ura (Formedium #DCS0061), filter-sterilized (Millipore Express ®PLUS 0.22 μm PES, Merck, Darmstadt, Germany).
– SC-Ura/Ade/Met (1 L): 6.7 g/L Yeast Nitrogen Base without amino acids (Formedium #CYN0410), 20 g/L D(+)-Glucose (Formedium #GLU04), 0.77 g/L CSM Triple Drop-out –Ade –Met –Ura (Formedium #DCS0901), filter-sterilized (Millipore Express ®PLUS 0.22 μm PES, Merck, Darmstadt, Germany).
– SORB: 1 M Sorbitol, 100 mM LiOAc, 10 mM Tris-HCl pH 8.0, 1 mM EDTA pH 8.0, filter-sterilized (Millipore Express ®PLUS 0.22 μm PES, Merck, Darmstadt, Germany).
– Plate mixture: 40% PEG3350, 100 mM LiOAc, 10 mM Tris-HCl pH 8.0, 1 mM EDTA pH 8.0, filter-sterilized (Millipore Express ®PLUS 0.22 μm PES, Merck, Darmstadt, Germany).
– Recovery medium: YPAD medium with 0.5 M sorbitol, filter-sterilized (Millipore Express ®PLUS 0.22 μm PES, Merck, Darmstadt, Germany).
– Competition medium: SC-Ura/Ade/Met medium with 200 μg/mL methotrexate (Chemie Brunschwig AG), 2 % DMSO.
– Prime Buffer: 0.1 M EDTA-KOH, pH 7.5, 10 mM DTT
– Zymolyase Buffer: 20 mM K-phosphate, pH 7.2, 1.2 M Sorbitol, 0.4 mg/mL Zymolyase 20T (amsbio, USbiological), 100 μg/mL RNase A
– Homemade P1: 50 mM Tris-HCl pH 8.0, 10 mM EDTA, 100 μg/mL RNase A
– Homemade P2: 200 mM NaOH, 1% SDS

### DHFR-PCA

The small-scale yeast transformation, DHFR-PCA, and DHFR-PCA data processing were performed as described previously^13^, with a few modifications.

The yeast growth was performed in 75 μL of competition medium without any compound present, and the yeast was grown in a 384-well microplate (384-well, PP, V-form, Greiner AG, Vienna, AT).

### Library synthesis and cloning

Library curation, synthesis, and cloning were performed as described previously^13^; in brief, MaSIF-mimicry hits were truncated, and low-quality truncations were filtered using a normalized EvoEF2 score < 3 kJ/mol/residue, normalized SASA ≤ 122 Å^2^, and other criteria. The truncated protein sequences were then back-translated and codon-optimized using DNA chisel^86^. Next, restriction sites (NheI and HindIII) were added to the DNA sequence to flank primer annealing sites. The library was synthesized by TWIST as oligo pools, PCR-amplified (12 cycles), digested, and cloned into our backbone pDL5 containing DH-CRBN and an FR-insertion site.

### GluePCA

The large-scale yeast transformation, GluePCA, DNA extraction, and data analysis were performed in three replicates, as described in Diss *et al.*^57^ and Galli, Xiao *et al.*^13^ with slight modifications.

#### 1. Large-scale yeast transformation

Overnight cultures (OC) were grown in 15 mL of YPAD and used to inoculate 100 mL of YPAD in the morning, which was then grown to an OD600 of 1.2-1.6. The transformation mix contained 4 mL SORB, 100 μL of 10 mg/mL preboiled salmon sperm DNA (Agilent Technologies, Santa Clara, CA), and 10 mL Plate Mixture. Finally, this transformation was used to inoculate 100 mL of SC-Ura in a 1 L Erlenmeyer flask, and 10 μL of the transformation was plated on an SC-Ura plate to estimate transformation efficiency.

#### 2. GluePCA

When the transformed cultures reached saturation (after ∼48 h), 100 mL of Competition medium ± pomalidomide was inoculated to an OD600 of 0.05. To prevent the accumulation of mutations and ensure reproducibility across the three replicates, the library was grown for up to 35 h.

#### 3. DNA extraction

Due to the different volumes used in our previous study, DNA extraction was performed using 800 μL of homemade P1 buffer, homemade P2, and QIAGEN N3 buffer (QIAGEN, Hilden, Germany). DNA was eluted in 50 μL QIAGEN elution buffer EB (QIAGEN, Hilden, Germany).

#### 4. Plasmid concentration determination and sequencing

No modifications were made during the qPCR plasmid concentration determination. For the sequencing library preparation, 280 million molecules were used as input. PCRs were performed as described. Finally, the library was sequenced on the AVITI (Element Biosciences, San Diego, CA) with a 150 bp paired-end run and spiked with a 25% PhiX phage library to improve sequencing quality.

#### 5. Sequencing data processing and binding score calculation

FASTQ files were imported into R using the Mutscan^87^ package. Raw reads were filtered to retain sequences with an average quality score ≥ 30, allowing for silent mutations, and subsequently collapsed at the amino acid level. For each variant *i* in replicate *r*, an enrichment score (ES) was computed as the ratio of its frequency after versus before selection.

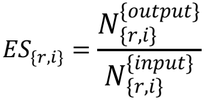

Sequences with <10 reads in one of the three DMSO replicates were excluded. After filtering, we retained 1,896 variants, which represent 95% of the library. Replicate comparisons showed high reproducibility, with Pearson correlations of approximately 0.97 for the DMSO condition. In these analyses, the ES was calculated using DMSO as the input, and, to normalize, a limma trend (limma package^88^) was fitted to obtain the final log2FC. In addition, the DMSO condition was also used to correct for abundance, since little to no growth was expected without the compound.

## Data availability

All DNA sequencing data have been deposited in the Gene Expression Omnibus (GEO) and will be accessible under accession number **GSE333616**.

## Code availability

The surface mimicry code, along with installation instructions, is available via GitHub under an MIT license at https://github.com/xiaosh9527/masif_mimicry.

## ACKNOWLEDGEMENT

We thank all former and current members of the Correia and Thomä laboratories. We are grateful to the Genomics Facility at the FMI and the Gene Expression Core and the Biomolecular Screening Facility at the EPFL. We also thank Drs. Anne-Florence Bitbol and Pedro Beltrao for discussions and constructive advice on this work.

## AUTHOR CONTRIBUTIONS

S.X. and B.E.C. conceived the study. S.X., A.S., and B.E.C. conceived the surface mimicry pipeline. S.X. developed the surface mimicry algorithm with help from A.M.D.-R. and Y.W. S.X. and S.A. designed computational experiments to predict cross-species PPIs. Under B.E.C.’s supervision, S.X. conducted the surface mimicry screen and analysis. S.X., P.G., S.I., and S.A. analyzed the computational results. Y.M. conducted the filter pipeline for the *bonsai* library. P.G. performed GluePCA assays for the *bonsai* library and PCA assays for cross-species PPIs. M.M.B. and N.H.T. provided extensive feedback during the early stages of manuscript assembly. S.X., P.G., and B.E.C. wrote the manuscript with input from all authors.

## SUPPLEMENTAL DATA

**Figure S1.**
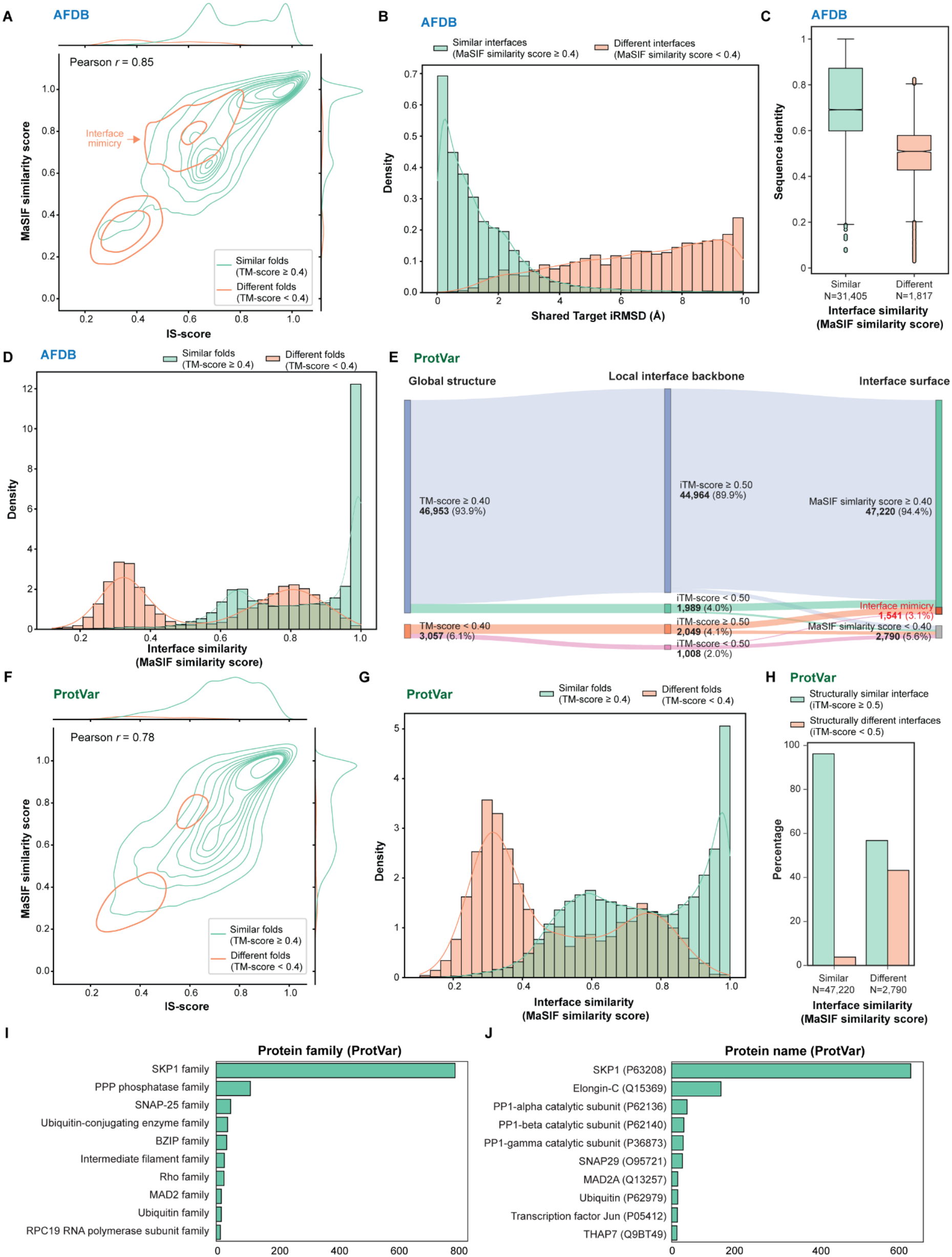
Homology analysis for aligned interfaces of selected PPI pairs in AFDB and ProtVar. **(A)** Joint density and marginal distributions of MaSIF similarity scores and iAlign IS-scores for AFDB interface pairs, grouped by global structural similarity (TM-score ≥ 0.40 or < 0.40). The Pearson correlation coefficient is indicated; the arrow highlights interface mimicry among proteins with low global structural similarity. **(B)** Distributions of shared-target interface RMSD (iRMSD) following MaSIF-mimicry alignment of the binding-partner surfaces, grouped by interface surface similarity. Histograms are normalized to probability density within each group. **(C)** Interface sequence identity reported by iAlign for AFDB pairs with similar (MaSIF similarity score ≥ 0.40; n = 31,405) or different (< 0.40; n = 1,817) interfaces. **(D)** Distributions of MaSIF similarity scores for AFDB pairs with similar or different global structures. Histograms are normalized to probability density within each group. **(E)** Sankey diagram classifying 50,010 ProtVar interface pairs using the same criteria as in Fig. 2A. Interface-mimicry pairs comprise 1,541 pairs (3.1%). Ribbon widths represent pair counts; percentages are relative to all analyzed ProtVar pairs. **(F-G)** Corresponding ProtVar analyses of the relationship between MaSIF similarity scores and iAlign IS-scores **(F)** and the distributions of MaSIF similarity scores grouped by global structural similarity **(G)**. **(H)** Percentages of ProtVar pairs with similar (iTM-score ≥ 0.50) or different (< 0.50) interface backbones within each surface-similarity category. Group sizes are indicated below the bars. **(I-J)** The ten most frequently represented shared target protein families **(I)** and proteins **(J)** among surface-similar ProtVar pairs (MaSIF similarity score ≥ 0.40).

**Figure S2.**
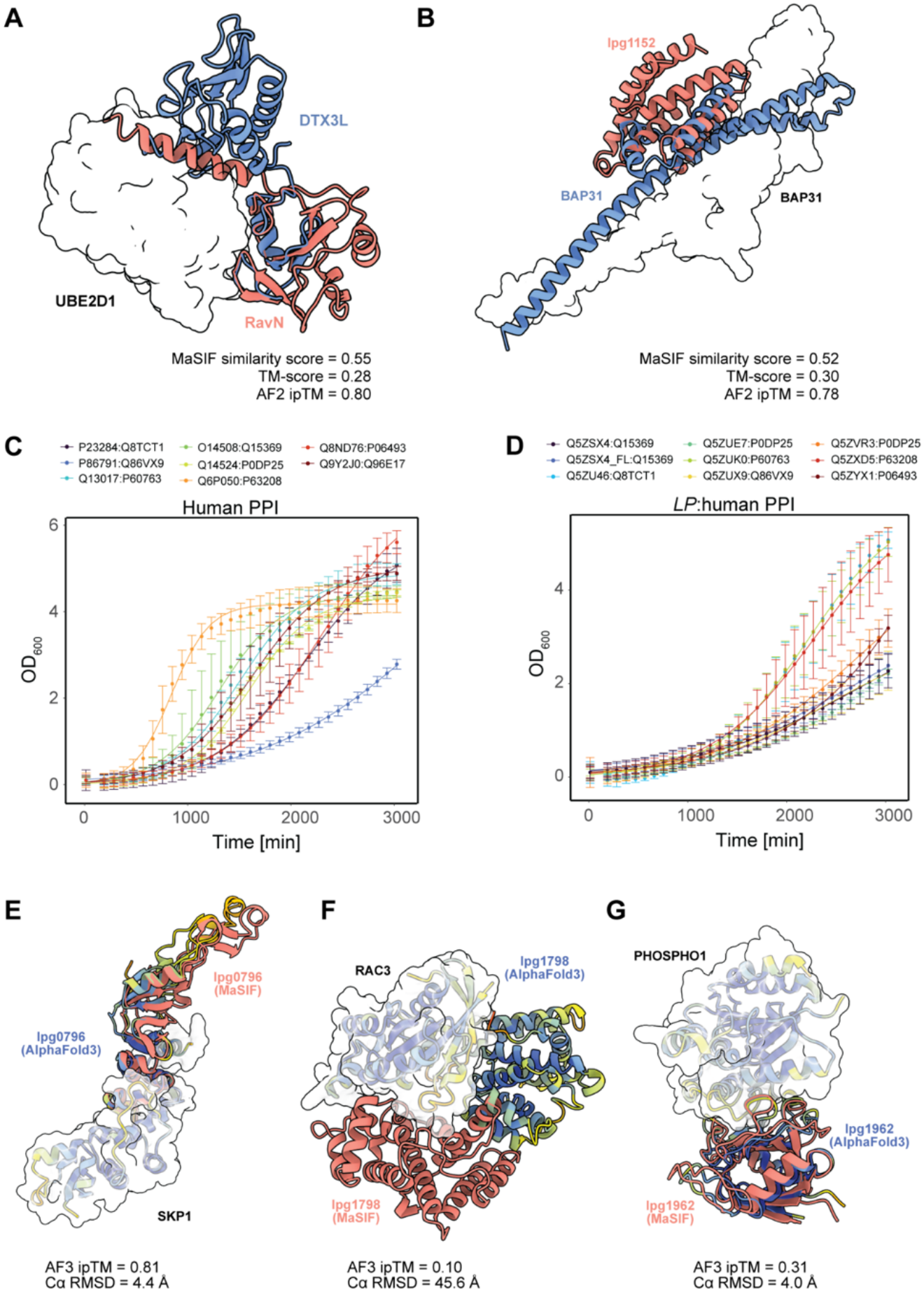
Predicted cross-species PPIs between human and *L. pneumophila*. (**A-B**) The predicted interactions between human UBE2D1 and the *L. pneumophila* effector RavN (A) and between human BAP31 and the *L. pneumophila* effector lpg1152 (B). Quantitative scores for MaSIF similarity, TM-score, and ipTM are indicated below. (**C-D**) PCA comparing representative human-human PPIs (**C**) and *L. pneumophila*-human PPIs (**D**), measured as optical density (OD_600_). Curves show the mean ± s.d. across replicates. (**E-G**) Comparisons between MaSIF-mimicry and AF3 predictions of the complex (aligned to the human proteins), with ipTM and the Cα RMSD between *L. pneumophila* effectors, are shown below. AF3-predicted structures are colored by each residue’s pLDDT value.

**Figure S3.**
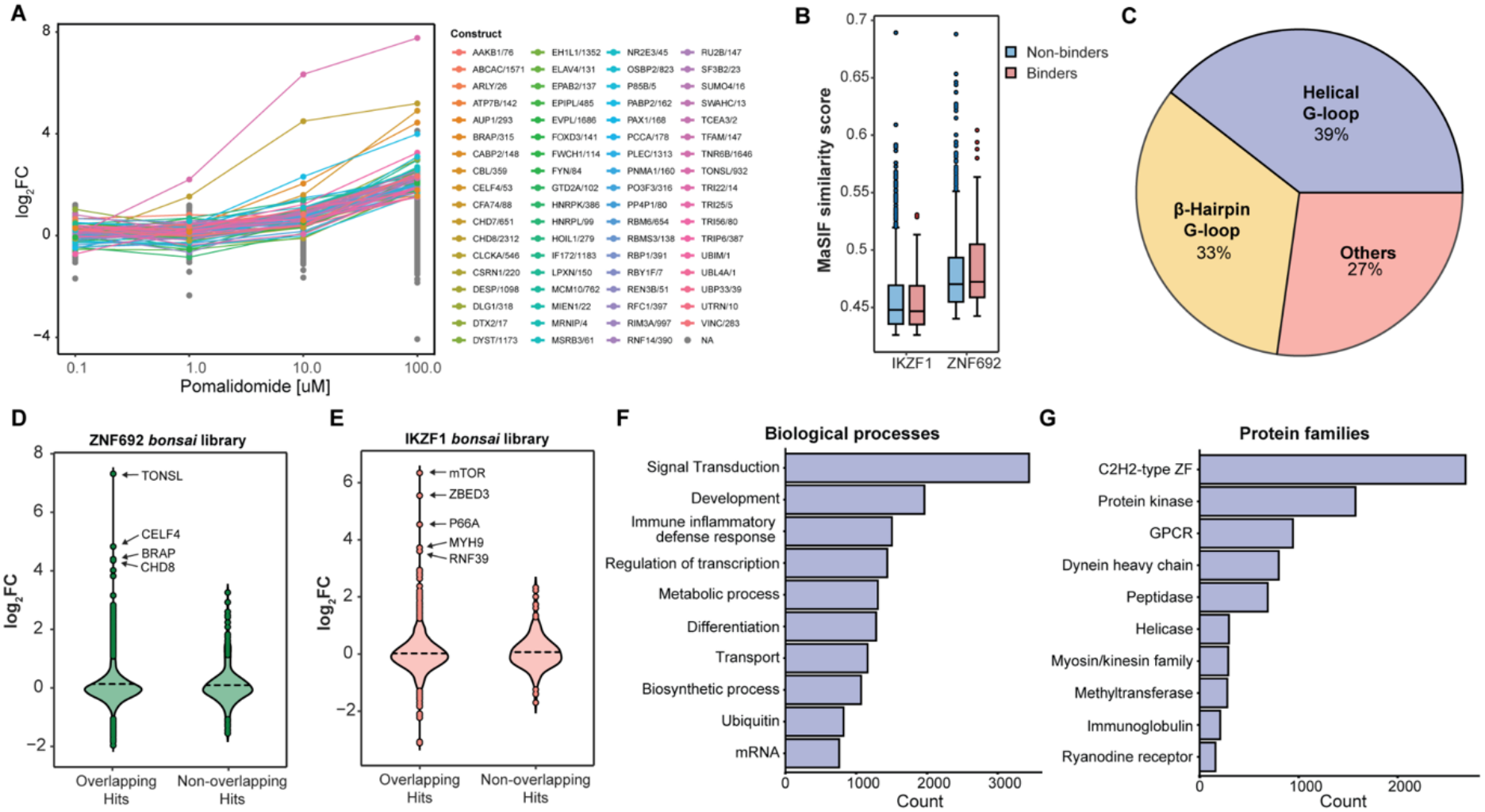
Experimental validation of the ZNF692 ZF4 *bonsai* library using GluePCA. (**A**) GluePCA of the ZNF692 mimicry library at 0.1, 1, 10, and 100 µM pomalidomide to test dose-dependency. Colored constructs are hits at 100 µM. (Biological replicates = 3; each point indicates the mean of the experimental replicates). (**B**) Comparison of MaSIF mimicry score distributions between the two libraries for identified binders and non-binders. (**C**) Percentage of predicted binding-mode categories among experimentally identified binders. (**D**) Comparison of log_2_FC values between constructs identified to be mimics of both IKZF1 and ZNF692 and those that are only ZNF692 mimics in the ZNF692 *bonsai* library. (**E**) Comparison of log_2_FC values between constructs identified to be mimics of both IKZF1 and ZNF692 and those that are only IKZF1 mimics in the IKZF1 *bonsai* library^13^. (**F**) The top 10 biological processes that the computational mimicry hits of ZNF692 participate in. (**G**) The top 10 protein families that the computational mimicry hits of ZNF692 belong to.

**Figure S4.**
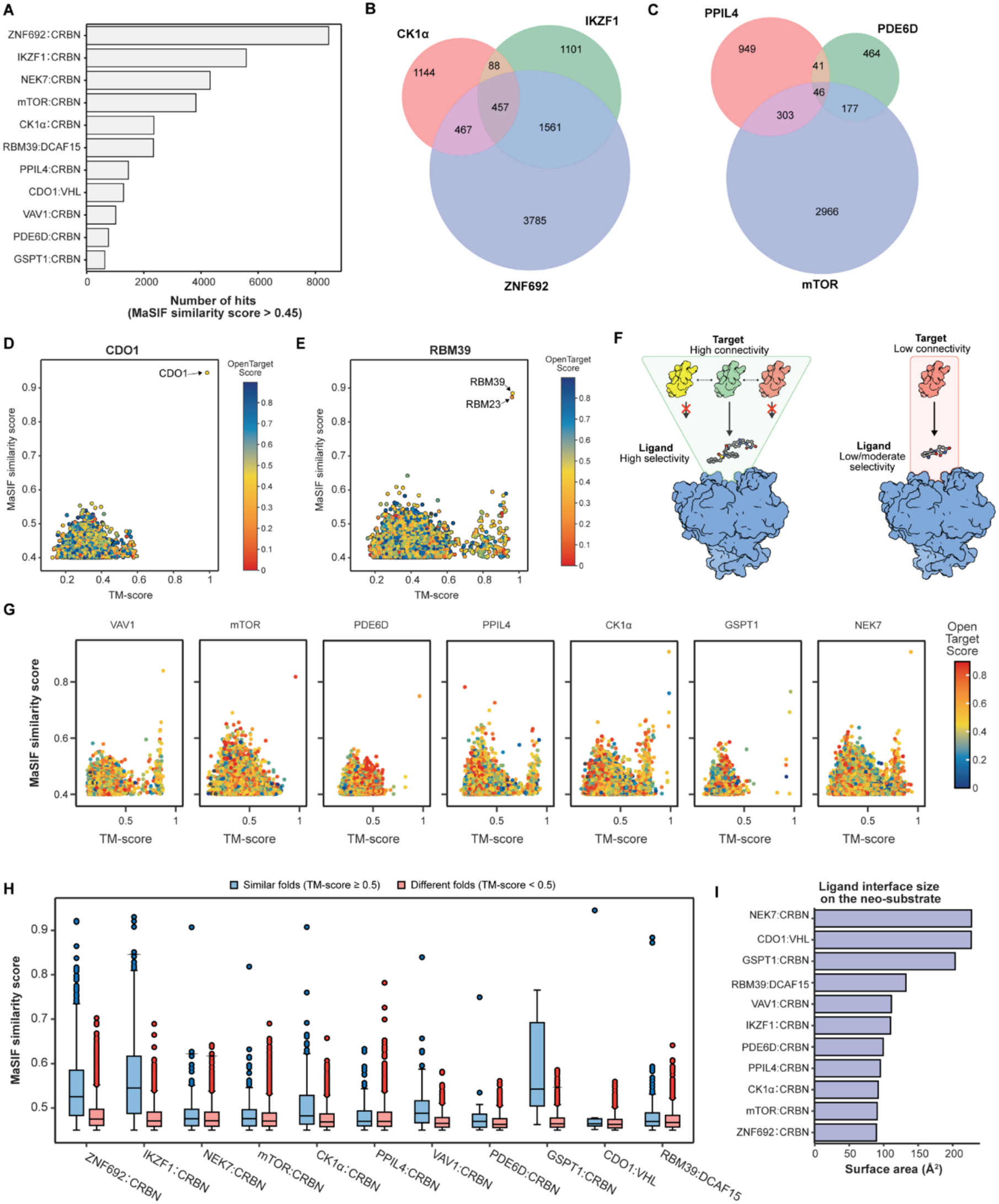
Proteome-wide MaSIF-mimicry screening for publicly available neosubstrates. (**A**) Total number of hits (MaSIF similarity score ≥ 0.45) across 11 different query interfaces. (**B**) Venn diagram of the mimicry hits (MaSIF similarity score ≥ 0.45) of neosubstrates, including Ck1α, Ikaros, and ZNF692, for CRBN-pomalidomide and –lenalidomide. (**C**) Venn diagram of the mimicry hits (MaSIF similarity score ≥ 0.45) of neosubstrates, including PPIL4, PDE6D, and mTOR, for CRBN–FPFT-2216^26,27^. (**D-E**) MaSIF similarity score and TM-score for identified computational hits from the human proteome using CDO1 (D) and RBM39 (E) as queries, respectively. Points are colored by Open Targets association score. (**F**) Schematic of the interplay between degron-mimic prevalence and ligand selectivity in interaction specificity. (**G**) MaSIF-mimicry search results for all other CRBN neosubstrates apart from IKZF1 and ZNF692, with computational hits plotted by their MaSIF similarity score and TM-score against the query interfaces and structures. (**H**) Distribution of MaSIF similarity scores for hits of all CRBN neosubstrates divided by their structural homology to the query structure. (**I**) Ligand buried surface area on the neosubstrates for publicly available ternary structures involving E3 ligases.

**Figure S5.**
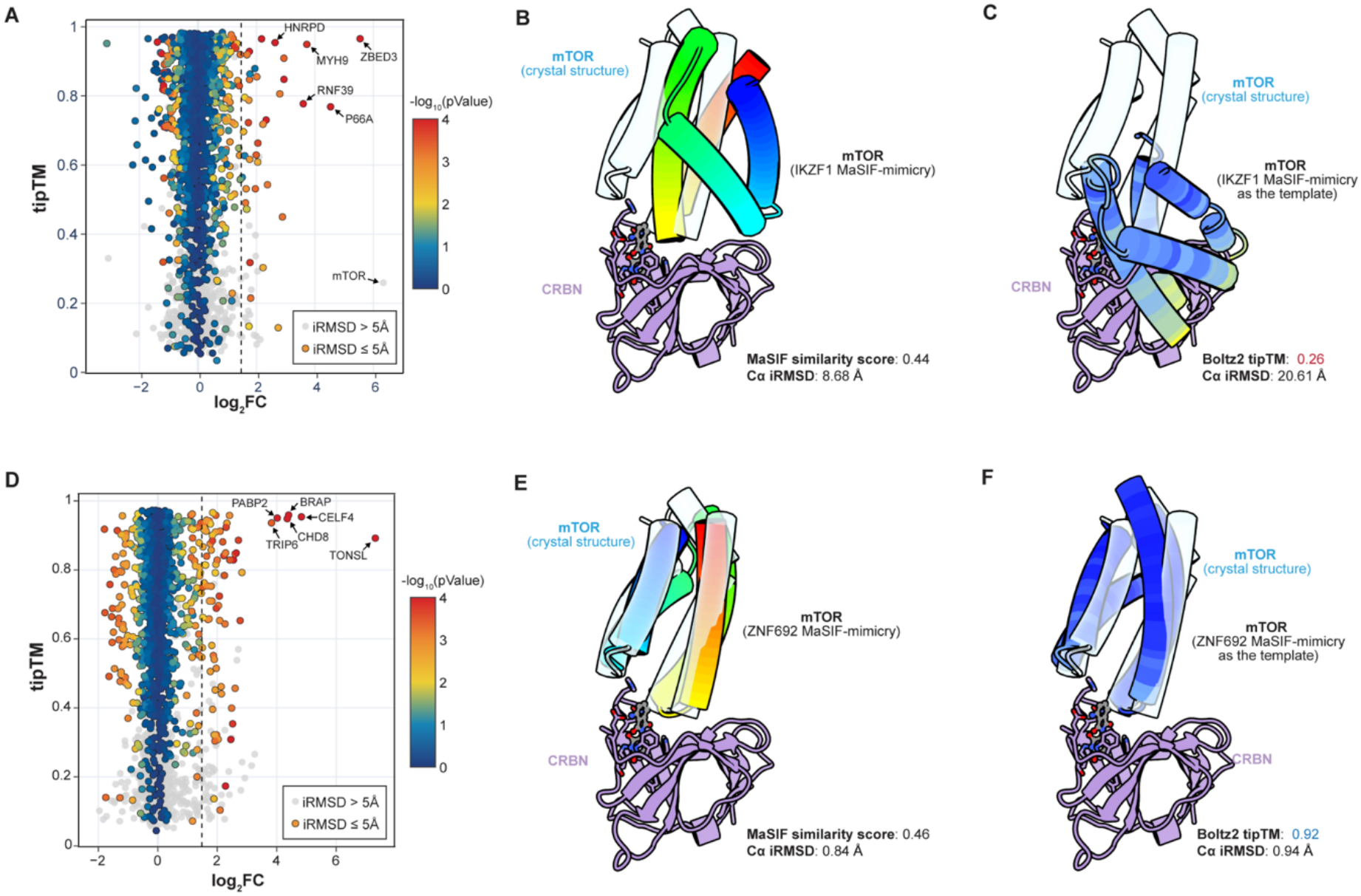
Boltz-2 prediction of binders identified in the *bonsai* libraries using poses generated by MaSIF-mimicry as templates. (**A**) Relationships between the tipTM score of Boltz-2 and the log_2_FC of the candidates in the IKZF1 *bonsai* library^13^, with each colored by its –log_10_(p-value). Predictions that lack self-consistency (i.e., interface RMSD > 5 Å) are colored light gray. (**B**) Predicted binding pose of mTOR to CRBN-pomalidomide generated by MaSIF-mimicry using IKZF1 (PDB: 6H0F) as the query, with MaSIF similarity score and Cα iRMSD to the crystal structure of mTOR binding to CRBN in the presence of FPFT-2216 (PDB: 9NGT) displayed below. (**C**) Boltz-2-generated predictions of mTOR binding to CRBN-pomalidomide using the MaSIF-mimicry alignment pose, with IKZF1 as the query, with the tipTM and Cα iRMSD shown below. mTOR is colored by the predicted Local Distance Difference Test (pLDDT) score. (**D**) Relationships between the tipTM score of Boltz-2 and the candidates’ log_2_FC in the ZNF692 *bonsai* library, with each colored by its –log_10_(p-value). Predictions that lack self-consistency (i.e., interface RMSD > 5 Å) are colored light gray. (**E**) Predicted binding pose of mTOR to CRBN-pomalidomide generated by MaSIF-mimicry using ZNF692 as the query (PDB: 6H0G), with MaSIF similarity score and Cα iRMSD to the crystal structure of mTOR binding to CRBN in the presence of FPFT-2216 displayed below. (**F**) Boltz-2-generated predictions of mTOR binding to CRBN-pomalidomide using the alignment pose generated by MaSIF-mimicry, using ZNF692 as the query, with the tipTM and Cα iRMSD displayed below. mTOR is colored by the pLDDT score.

